# Towards a Syndromic Approach: Evaluating General Health Surveillance Data from Free-ranging Wild Birds in Switzerland

**DOI:** 10.64898/2026.12.30.776238

**Authors:** Isabelle Wethli, Anna-Sophia Stocker, Mirjam Pewsner, Simone Roberto Rolando Pisano, Lars Straub, Caroline Schlaufer, Salome Dürr, Saskia Keller

**Affiliations:** Institute for Fish and Wildlife Health, Department of Infectious Diseases and Pathobiology, Vetsuisse Faculty, University of Bern, Bern, Switzerland; Multidisciplinary Center for Infectious Diseases (MCID), University of Bern, Bern, Switzerland; Veterinary Public Health Institute, Department of Clinical Research and Veterinary Public Health, Vetsuisse Faculty, University of Bern, Bern, Switzerland; Institute of Bee Health, Department of Clinical Research and Veterinary Public Health, Vetsuisse Faculty, University of Bern, Bern, Switzerland; KPM Center for Public Management, University of Bern, Bern, Switzerland

**Keywords:** Wildlife health Surveillance, syndrome surveillance, Avian mortality

## Abstract

Wildlife health surveillance (WHS) is a crucial component not only for wildlife conservation but also for human, animal and ecosystem health. However, existing surveillance systems are challenged because of factors such as uneven geographic coverage, species bias, and resource-intensive post-mortem investigations. Syndromic surveillance, based on observable pre-diagnostic signs, may offer a promising approach, complementary to currently applied post-mortem investigations. This study evaluated long-term data from the Swiss General Wildlife Health Surveillance (GWHS) to assess causes of morbidity and mortality in free-ranging wild birds between 2000 and 2022 and to explore the feasibility of a syndromic surveillance system.

The dataset includes pathology data from 1252 birds of 88 different species, with songbirds (42%) and raptors (30%) most frequently submitted. Infectious diseases accounted for approximately one third of diagnoses and were primarily driven by large-scale, spatiotemporally associated outbreaks—most notably Usutu virus infection, salmonellosis and trichomonosis—in songbirds and pigeons. Trauma and intoxication represented the most common non-infectious causes of causes of morbidity and mortality (35%), disproportionately affecting raptors.

Based on the case histories and visible findings during post-mortem examination (behaviour or external abnormalities), we defined observable behavioural and physical signs (syndromes) in a non-expert terminology and analysed their association with post-mortem diagnoses. Several syndromes were non-specific and associated with multiple diagnoses, others showed strong or plausible associations, such as visible injuries with trauma, neurological behavioural signs with intoxication or trauma in raptors, and beak or respiratory abnormalities with trichomonosis in passerines. Species-specific patterns and combinations of syndromes improved the strength of associations.

Within a stakeholder workshop, we evaluated the defined syndromes and summarised the requirements, challenges, and potential applications of a syndrome-based monitoring system. Based on these insights, we identified key steps for its implementation.

Our findings demonstrate that syndromes’ observation by non-professionals in the field can provide meaningful detection of underlying disease processes and highlight the potential of syndromic surveillance as a complementary tool to existing WHS. We believe that integrating participatory, syndrome-based reporting could enhance early detection of disease events and improve coverage in wildlife health monitoring systems.

## 1. Introduction

The protection of healthy wildlife populations is widely recognised as a key pillar of global health and ecological resilience [1]. However, wildlife health is increasingly threatened by habitat loss, climate change, environmental pollution and emerging infectious diseases [2]. Increasing interactions among humans, domestic animals, and wildlife further elevate the risk of pathogen spillover and spillback, as well as disease emergence [3]. In this context, wildlife health surveillance (WHS) plays a crucial role in detecting and monitoring wildlife health threats and contributes to the protection of wildlife, human and ecosystem health [4,5].

Traditionally, WHS relies on two complementary strategies: (1) general or scanning WHS (GWHS) based on opportunistic carcass collection and post-mortem investigations across species and (2) targeted surveillance, focusing on specific pathogens, diseases or host species [6,7]. More recently, additional approaches such as syndromic surveillance have been developed, using pre-diagnostic data from sources including citizen science initiatives, wildlife rehabilitation centres and hunting authorities [8–14]. These approaches may facilitate earlier detection of disease clusters and can support timely management responses [15]. Integrating such surveillance data with population monitoring—referred to as integrated wildlife monitoring—further enhances the assessment of disease dynamics and impacts [16,17].

In Switzerland, GWHS is conducted nationwide primarily by a single institution, the Institute for Fish and Wildlife Health (FIWI), Veterinary Faculty, University of Bern, with additional regional contributions from other laboratories [18]. Syndromic information is partially captured through the Swiss Federal hunting statistics, which record the numbers of wild animals, hunted, found dead or culled for health reasons [19]. Population monitoring is further supported by national and stakeholder-based systems, including those of info fauna, Switzerland’s national centre for collecting and managing wildlife occurrence and monitoring data, and the Swiss Ornithological Institute, particularly for birds [20,21].

Despite this established system, several limitations have been identified [22]. Surveillance efforts are largely focused on mammalian such as ungulates and carnivores and few bird species regulated by hunting law [23], whereas data for many other wildlife taxa remain limited. Furthermore, carcass submissions to GWHS depend heavily on the likelihood of carcass detectability and the awareness, motivation and interests of potential submitters, introducing potential biases in the surveillance data. In addition, wildlife health and population data are fragmented across multiple stakeholders, with limited data harmonisation and timely sharing at national level [22, 24].

Wild birds represent a particularly interesting group for expanding surveillance efforts. They are widely appreciated by the public, resulting in strong engagement from both professional and amateur ornithologists, and extensive volunteer-based monitoring networks [20,25]. At the same time, avian diseases such as salmonellosis, chlamydiosis or mosquito-borne flaviviruses (Usutu, West Nile virus) pose risks to both biodiversity and public health [26–32]. Improving the detection and understanding of disease occurrence in wild birds is therefore essential for conservation and public health interventions.

In this study, we aim to address current gaps in Swiss GWHS by exploring the potential of a participatory syndromic surveillance approach in free-ranging wild birds. Using data from the Swiss GWHS, we (1) provide an overview of causes of mortality and morbidity in wild birds submitted between 2000 and 2022; (2) develop a list of observable syndromes suitable for field-based detection; (3) analyse associations between these syndromes and the corresponding diagnoses and (4) explore the perceived feasibility of a participatory, syndrome-based surveillance system through a stakeholder workshop.

## 2. Material and methods

### 2.1 Study area and carcass submission

The Institute for Fish and Wildlife Health (FIWI) conducts post-mortem investigations on free-ranging wildlife from Switzerland and the Principality of Liechtenstein. Bird carcasses are submitted either opportunistically within the framework of the Swiss GWHS programme by various stakeholders or through targeted investigations (e.g. research projects, disease outbreaks, or forensic cases) initiated by national authorities or research collaborators. Switzerland can be broadly divided into three main biogeographical regions: the Jura Mountains (west), the Swiss Plateau (central lowlands with high human population density) and Alpine Mountain Range (Fig 1).

**Figure 1:**
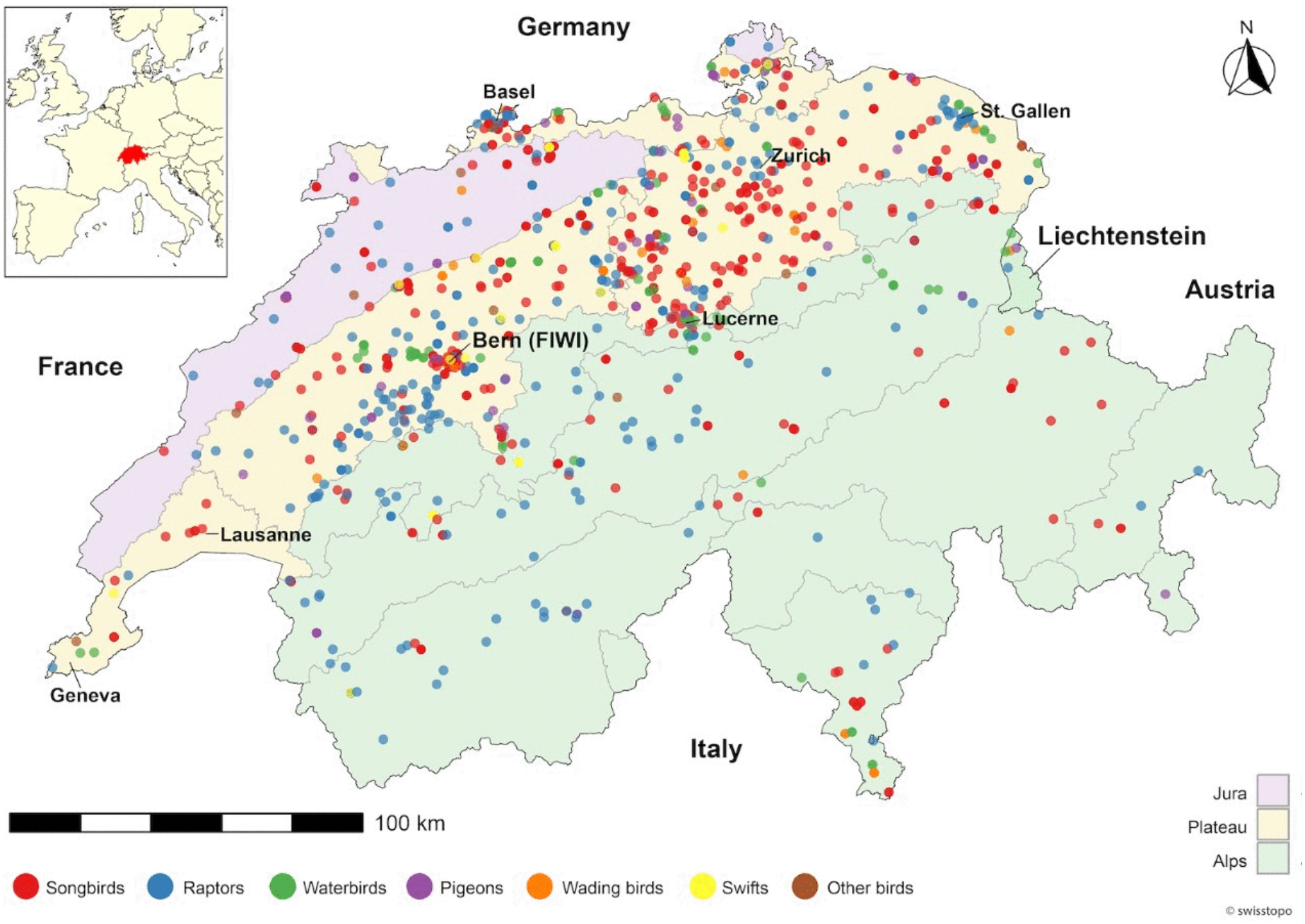
Geographic distribution of free-ranging wild bird carcasses submitted to the Institute for Fish and Wildlife Health across Switzerland and the Principality of Liechtenstein between 2000 and 2022 divided into seven taxonomic and ecological bird groups.

### 2.2 Study material

Between 2000 and 2022, 1’314 post-mortem investigations of free-ranging wild birds were conducted at the FIWI. Of these, 1’252 cases were included in the study, while 62 were excluded due to advanced autolysis or incomplete carcasses that precluded reliable examination. Diagnostic procedures were largely consistent throughout the study period, although variations occurred due to changes in personnel and institutional organisation [22,33,34]. All cases underwent macroscopic examination, with histopathology performed in 852 cases (68%). Additional ancillary tests (e.g. parasitological, bacteriological, mycological, virological and toxicological analyses) were conducted as deemed necessary by the case-responsible examiners. Ancillary analyses were performed either at the FIWI or in collaboration with specialised institutions within the Vetsuisse Faculty, Switzerland or externally. Further details are provided in the supporting Information (S1 Table).

### 2.3 Data management

#### 2.3.1 Post-mortem investigation records

Post-mortem investigation records were available either as paper archives (2000–2011) or as digital PDF files within a laboratory information management system (2011–2022, Polypoint AG, Guemligen, Switzerland). Data were extracted into a structured database (Microsoft Excel 365, Microsoft Corporation, Redmond, Washington, USA), either manually (paper records) or using a customised extraction tool for digital records [35]. Extracted variables included animal signalment, carcass discovery details, and post-mortem investigation data. Further details on variable categorisations and definitions of the data are described in detail within the supporting information (S2 Table).

Bird species were grouped into seven “bird groups” (S3 Table), based on taxonomic and ecological criteria. Temporal variables (year and season) were derived from the reported discovery date, and spatial data were standardised using Swiss national coordinates (CH1903+/LV95). “Case history” provided by submitters included information on carcass discovery details, observed clinical signs and/or additional field observations.

The primary diagnosis was defined as the most likely cause of morbidity and mortality (CMM), as determined by the original case examiner based on macroscopic findings, histopathology and ancillary test results. CMM was classified as infectious or non-infectious and further grouped into predefined categories (infection, trauma, intoxication, non-specific inflammation, neoplasia, or miscellaneous for infrequently recorded diagnoses). Cases without a definitive primary diagnosis were classified as “unidentified CMM”. “Secondary diagnoses” were recorded when additional relevant findings were present but were considered to contribute less to morbidity and mortality than the primary diagnosis. They were classified using the same predefined categories.

#### 2.3.2 Syndrome definition

Syndromes were defined as externally observable clinical signs suitable for detection in the field and were categorised as behavioural and physical. Behavioural syndromes were derived from descriptions of clinical signs or abnormal behaviour in live birds reported by submitters within the case history. Physical syndromes were based on externally visible abnormalities documented either in case histories or within the macroscopic description of the carcass. Physical syndromes were further assigned to one of five anatomical regions (beak, head, trunk, plumage/wings, and legs) according to their anatomical location. Cases without identifiable syndromes were classified as “no syndrome assigned”. Multiple syndromes could be recorded per case.

Syndrome definitions were developed by systematically screening case records for recurring terms, which were subsequently grouped into standardised categories. Additional syndrome categories were established where necessary. Terminology was selected to ensure interpretability by both professionals and non-specialists. A complete list of syndromes and corresponding descriptions is provided in Table 1.

**Table 1:** List of defined syndromes of free-ranging wild birds from Switzerland and Liechtenstein investigated between 2000 and 2020 at the Institute for Fish and Wildlife Health. Syndromes were defined based on behavioural and external physical changes reported within the post-mortem investigation records along with the number of associated cases. Multiple syndromes could be assigned to one case. For each syndrome, the correspondent descriptions and associated body regions are reported. Percentages are calculated relative to the total number of cases and may therefore sum to more than 100%. N= number of birds with syndrome assigned; % = Percentage of all birds with syndrome assigned.

| **Category** | **Syndrome** | **Definition** | **Body site** | **n** | **%** |
|---|---|---|---|---|---|
| **Behavioural syndromes** | Weakness | Apathy, lethargy, non-responsiveness, no fear | - | 227 | 18.1 |
|  | Neurological signs | Convulsion, tremor, eye movements, incoordination, circling movements | - | 107 | 8.5 |
|  | Inability to fly | Unsuccessful flight attempt | - | 57 | 4.6 |
|  | Abnormal respiration | Dyspnoea, tachypnoea, loud respiratory sounds | - | 34 | 2.7 |
|  | Lameness | Obvious lameness or mechanical inability to stand up | - | 29 | 2.3 |
|  | Crash | Sudden crash/fall from the sky | - | 19 | 1.5 |
|  | Diarrhoea | Observed diarrhoea | - | 18 | 1.4 |
|  | Vomitus | Regurgitation of food | - | 17 | 1.4 |
|  | Other behavioural changes | Non-specific behavioural abnormalities | - | 6 | 0.5 |
| **Physical syndromes** | Emaciation | Body score index 0–2 (including cachexia) | Trunk | 418 | 33.4 |
|  | Blood | Visible fresh blood | All | 301 | 24.0 |
|  | Injury | Skin laceration/abrasion, tissue exposed | All | 194 | 15.5 |
|  | Fracture | Obviously fractured bones or open fracture | Beak, leg, trunk, wing | 143 | 11.4 |
|  | Stained feathers | Feathers stained with faeces, dirt, oil and/or dried blood | Plumage/wing, trunk | 119 | 9.5 |
|  | Feather abnormalities | Discoloration, broken or missing feathers, sparse plumage | Plumage/wing | 101 | 8.1 |
|  | Beak adhesions | Food material or adhesions around beak | Beak | 60 | 4.8 |
|  | Masses/crusts/tumour-like growth | Unusual growth/crusts or tumour-like growth | All | 47 | 3.8 |
|  | Fluffed-up appearance | Fluffed-up plumage | Plumage/wing | 41 | 3.3 |
|  | Foreign body | Objects (bullets, metal, fishhooks, plastic) in feathers, beak or skin | All | 40 | 3.2 |
|  | Eye changes | Reddened, swollen, crusts, closed eyes | Head | 35 | 2.8 |
|  | Parasites | Visible maggots, fleas, lice, louse flies | All | 28 | 2.2 |
|  | Swelling | Marked swelling without obvious injury | All | 21 | 1.7 |
|  | Missing limb | Missing body part/extremity | Leg, wing | 15 | 1.3 |
|  | Tilted head | Abnormal neck position, torticollis | Head | 15 | 1.3 |
|  | Abnormal wing posture | Hanging/unused wing | Wing | 11 | 0.8 |
|  | Blackened/burnt skin or feathers | Burnt/blackened/charred feathers or skin | All | 10 | 0.8 |
|  | Discharge | Discharge (other than blood) from ears, eyes, beak, nose | Beak, head | 3 | 0.2 |
|  | Deformation | Abnormal shape | Beak, leg | 1 | 0.08 |
|  | Ear changes | Swollen, crusty, congested | Head | 1 | 0.08 |
| **No syndrome assigned** |  |  |  | 285 | 22.7 |

### 2.4 Statistical analysis and data visualisation

All statistical analyses were conducted in R version 4.2.1 [36] (Posit Software PBC, 2023). Data visualisation was performed using the ggplot2 package [37] and data manipulation was performed using dplyr [38]. Spatial and temporal patterns of bird submissions were visualised line plots and maps, and primary diagnoses were visualised in pie charts whereas association between syndromes and primary diagnoses were displayed in a heatmap. The number of cases for each combination was transformed using a logarithmic scale to facilitate visualisation of both common and rare events. Diagnoses recorded in fewer than five cases were grouped as “miscellaneous“.

Associations between syndromes and main as well as secondary diagnoses were explored descriptively using contingency tables and visualised as heatmaps. These tables summarised the frequency of each syndrome-diagnosis combination. To assess potential species-specific differences, analyses were stratified by the most submitted bird groups (pigeons, raptors, songbirds and waterbirds), focusing on the most reported syndromes within each group. Heatmaps were generated using the pheatmap package [39] and provided in supporting information S5. All other packages used in the analysis are listed in the references section [37–61].

Spatial analysis of Swiss submissions was conducted using the sf package [50]. The analysis incorporated geographical data from the large-scale topographic landscape model swissTLM3D [62], along with administrative units and national boundaries from swissBOUNDARIES3D [63]. Both landscape models cover the surveillance area and are available in a flexible vector format from the Swiss Federal Office of Topography (swisstopo). Layers for the division into biogeographical regions were derived from the website of the Swiss Federal Office for the environment (FOEN) [64]. Perplexity AI (perplexity.ai) was used to assist with refining the R code.

### 2.5 Stakeholder-Based Evaluation of Syndrome Definitions

To explore the feasibility of a syndromic surveillance system in a participatory approach, a stakeholder workshop involving 14 participants was held in November 2024. The participants were recruited through a convenience sampling process to include the most relevant stakeholders involved in wildlife monitoring, wildlife health surveillance and ornithology in Switzerland. Participants represented national and cantonal public administration including veterinary and hunting authorities, wildlife experts from academia, wildlife and ornithological organisations, and data science experts. The aim of the workshop was to understand the requirements for and challenges of a syndrome-based monitoring system, as well its potential applications from a stakeholder perspective. In addition, the proposed syndrome-based surveillance system approach and syndrome list was evaluated. One of the authors protocolled the workshop. The workshop notes and flipcharts from group discussions served as data sources for qualitative analysis. The analysis was conducted along the thematic analysis approach according to [65] to summarise requirements, challenges, and potential uses of a syndrome-based surveillance system.

## 3. Results

### 3.1 Wild bird submissions

A total of 1’252 cases representing 88 free-ranging bird species submitted between 2000 and 2022 were included in the study (S3 Table). Songbirds (Passeriformes) accounted for the largest proportion of submissions (n=525; 42%), followed by raptors (Accipitriformes, Falconiformes and Strigiformes; n=372; 30%). The remaining submissions comprised waterbirds (Anseriformes, Charadriiformes, Gruiformes, Podicipediformes and Suliformes; n=130; 10%), pigeons (Columbiformes; n=109; 9%), wading birds (Pelecaniformes and Ciconiiformes; n=71; 6%), swifts (Apodiformes; n=30; 2%) and other birds (Coraciiformes, Galliformes and Piciformes; n=15; 1%). The most frequently represented species were the common buzzard (*Buteo buteo*; n=110; 9%), Eurasian blackbird (*Turdus merula*; n=107; 9%) and feral pigeon (*Columba livia*; n=99; 8%).

Most birds originated from the Swiss Plateau (n=748; 69%), followed by the Alps (n=244; 22%), and the Jura mountains (n=96; 9%), with submissions clustering around major urban centres such as Basel, Bern, Zurich, Lucerne, and St. Gallen (Fig 1). For 151 cases, the exact discovery location was unavailable beyond the canton of origin.

Submission numbers increased over time, with a mean of 54 cases per year and annual totals ranging from 11 in 2004 to 163 in 2019 (Fig 2A).

**Figure 2:**
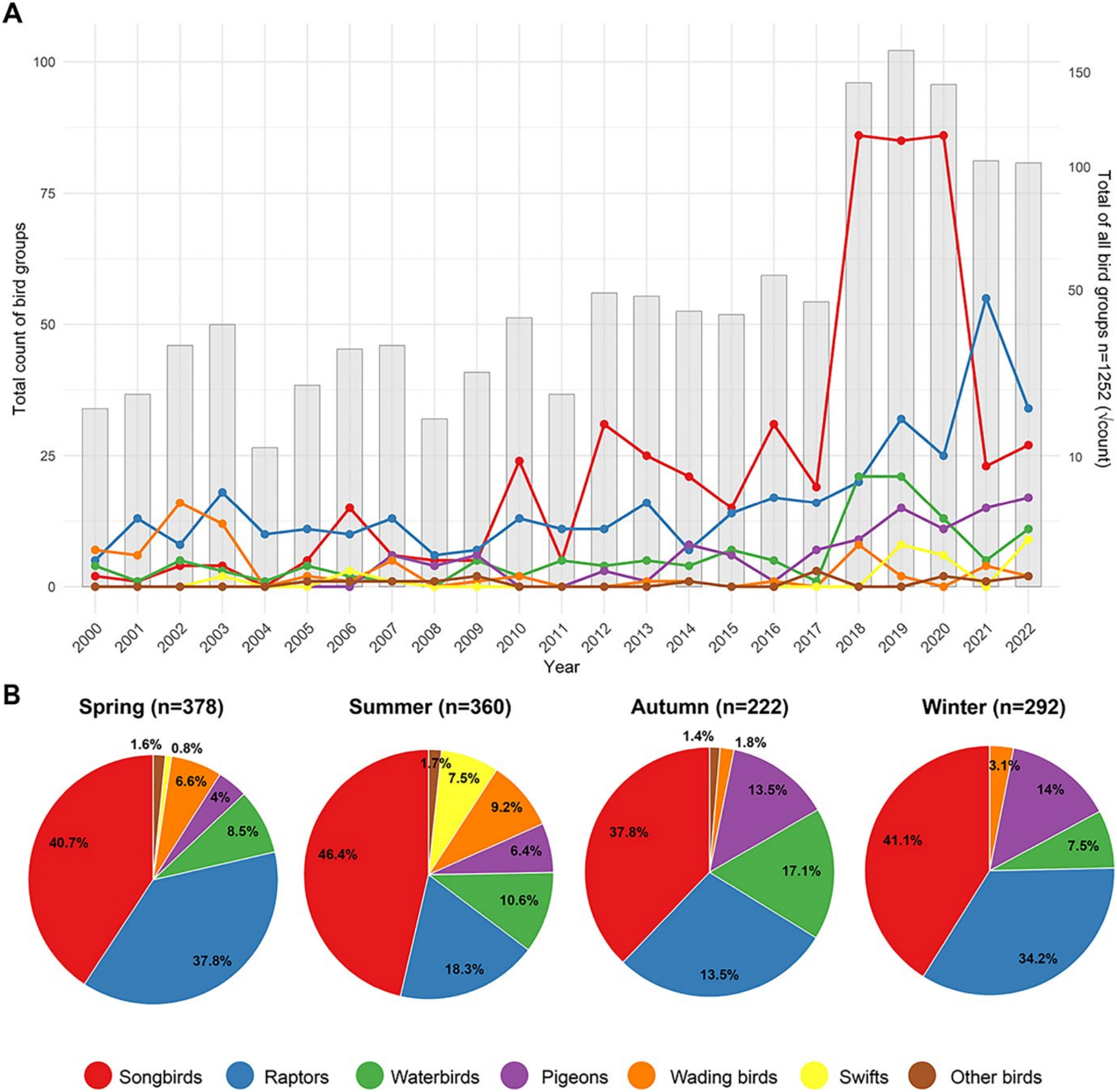
(A) Annual numbers of free-ranging wild birds examined at the Institute for Fish and Wildlife Health and included in this study. Coloured lines show the annual number of submissions for each of the seven bird groups and correspond to the left y-axis. Grey columns show the total annual number of birds submitted across all bird groups and correspond to the right y-axis, transformed into square root count (√count). (B) Seasonal distribution amongst bird groups throughout the study period are displayed as pie charts.

Submissions occurred throughout the year, with slightly higher numbers in spring (n=378; 30%) and summer (n=360; 29%) than in winter (n=292; 23%) and autumn (n=222; 18%) (Fig 2B). Most birds were classified as adults (n=796; 64%), whereas juveniles accounted for 20% (n=247), with 86% of birds were submitted in spring or summer. Males (n=595; 48%) were submitted more frequently than females (n=457; 37%); sex was not determined in 200 cases (15%).

### 3.2 Overview of causes of morbidity and mortality

Across the 1’252 examined birds, 101 different post-mortem diagnoses were identified as either primary diagnosis (n = 88) or secondary diagnosis (n=51) and reassumed into seven diagnostic categories (S4 Table). A primary diagnosis was assigned in 1’025 cases (82%), and a secondary diagnosis in 368 cases (29%). In the remaining cases (n=227, 18%), no primary diagnosis could be reached and the CMM remained unidentified. Unless stated otherwise, the following sections focus on primary diagnoses only (Fig 3) to maintain emphasis on the primary CMM, avoid excessive detail, and improve readability.

**Figure 3:**
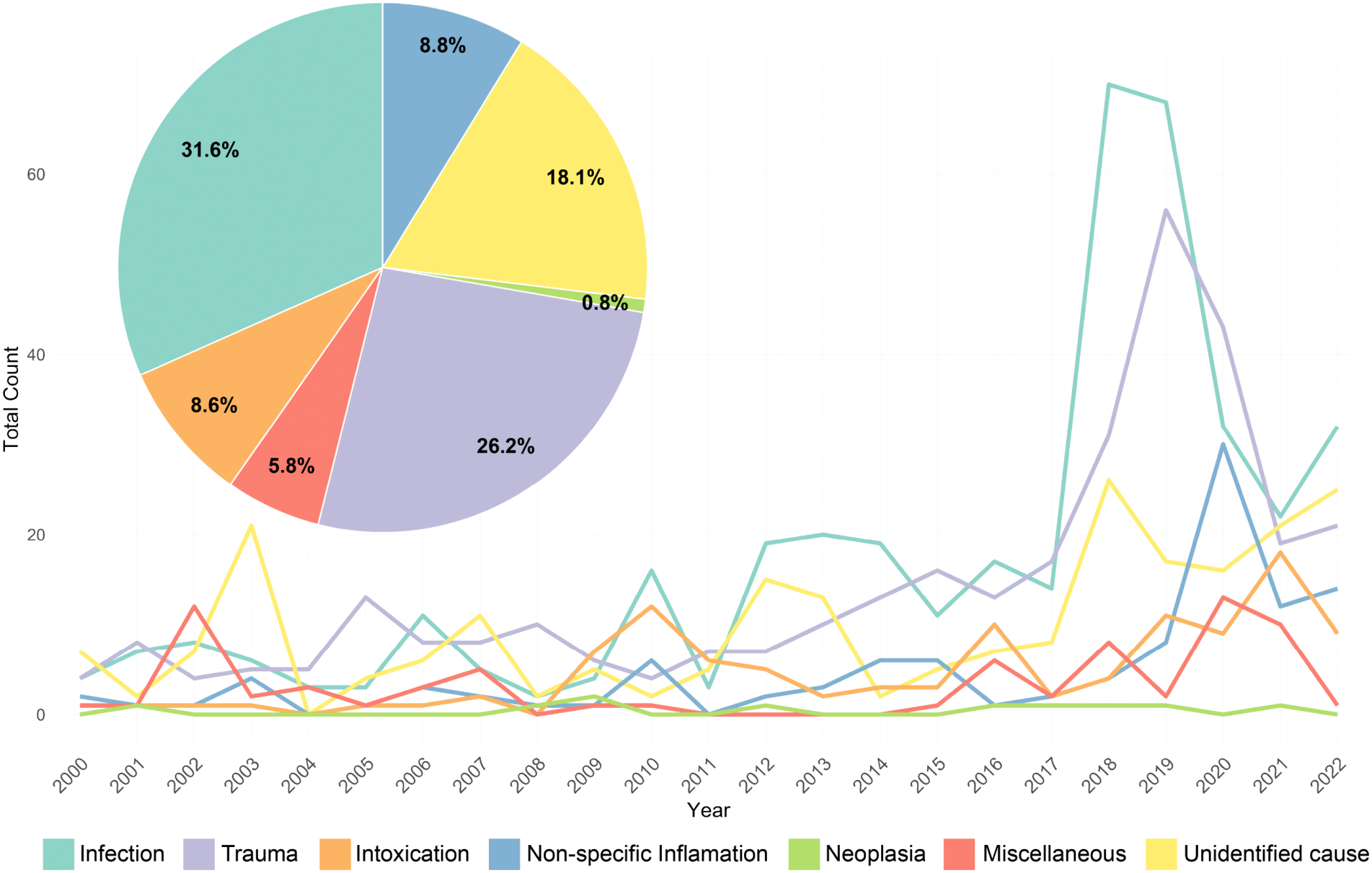
Diagnostic categories of primary diagnoses identified as cause of morbidity or mortality in free-ranging wild birds (2000–2022) submitted to the Institute for Fish and Wildlife Health.

Within the primary diagnosis (Fig 3), infectious diseases were the most common (n=396; 32%), followed by trauma (n=328; 26%), non-specific inflammation (n=110, 9%), intoxications (n=108, 9%), miscellaneous diseases (n= 73, 18%)and neoplasia (n=10, 1%). Absolute numbers of identified diagnoses increased between 2017 and 2021, in parallel with increasing submission numbers (Fig 3). More details regarding the primary and secondary diagnosis are provided in the supporting Information (S4 Table).

#### 3.2.1 Infectious diseases

Among the 396 cases with an infectious disease as primary diagnosis, parasitic infections were most common (n=158; 40%), followed by viral (n=148; 37%), bacterial (n=73; 18%) and fungal infections (n=19; 5%). The proportion of infectious diagnoses was highest in winter (n=134/292; 46%), followed by summer (n=121/360; 34%), autumn (n=73/222; 33%) and spring (n=68/378; 18%). Infections accounted for approximate half of diagnoses in songbirds (n=247/525; 47%) and pigeons (n=55/109; 51%).

Usutu virus infection and trichomonosis (*Trichomonas gallinae*) were the two most frequent infectious diagnoses, representing 23% (n=90) and 21% (n=84) of all infectious cases, respectively. Usutu virus was diagnosed predominantly in summer, when it accounted for 45% (n=53) of infectious cases, and affected mainly Eurasian blackbirds (n=68/90; 76%). Other positive species included additional passerines and isolated cases in a mallard duck (*Anas platyrhynchos*), a mute swan (*Cygnus olor*), a common swift (*Apus apus*), and a little owl (*Athene noctua*).

Trichomonosis (n=84) was most frequently diagnosed during the colder months (November to March), accounting for 29% (n=38) of infectious diagnoses in winter. It was nevertheless observed year-round, including 14 cases in summer. Nearly half of trichomonosis cases (n=39; 46%) were reported in proximity to bird feeding stations. The disease affected mainly finches, especially greenfinches (*Chloris chloris*; n=35), chaffinches (*Fringilla coelebs*; n=17) and Eurasian siskins (*Carduelis spinus*; n=10).

Salmonellosis caused by *Salmonella enterica* subsp. *enterica* serovar Typhimurium was the most frequent bacterial infection (n=43; 11% of infectious cases). It was observed mainly in winter, when it accounted for 23% of infectious diagnoses, and was uncommon in summer. As with trichomonosis, a substantial proportion of cases were found near bird feeding stations (n=15; 35%). Most cases occurred in finches and sparrows, although isolated cases were also recorded in mute swans, a white stork (*Ciconia Ciconia*), a yellow-legged gull (*Larus michahellis*), a Western barn owl (*Tyto alba*) and a great spotted woodpecker (*Dendrocops major*).

Pigeon paramyxovirosis (n=43) was the predominant diagnosis in feral pigeons accounting for 38% of all submitted pigeons and 11% of all infectious diagnoses. Its relative frequency increased in autumn and winter, when it represented 20% of all infectious diagnoses across bird groups.

Endoparasitic infections other than trichomonosis were frequently recorded as secondary diagnoses, but in 72 cases (18% of infectious diagnoses) they were considered the primary diagnosis. The most common parasite-related diagnoses varied by species and included avian malaria (*Plasmodium spp.*) in Eurasian blackbirds (n=9), capillariosis (*Capillaria spp*.) in raptors (n=10), and avian trypanosomiasis (*Trypanosoma spp*.) in Alpine swifts (*Tachymarptis melba*; n=7). Other parasitic infections were categorised as “other endoparasitosis” when coinfections with multiple species or an undefined species of parasite were present but the infection was considered as primary CMM. Aspergillosis was the most common fungal diagnosis (*Aspergillus sp*. or *fumigatus*; n=14; 4% of infectious cases) and affected several species, including common buzzards, white storks and feral pigeons.

Rare diagnoses (primary and secondary) observed in the dataset included tetanus in an Alpine chough (*Pyrrhocorax graculus*), circovirosis in a Eurasian nuthatch (*Sitta europaea*), herpesvirosis in a white stork and actinobacillosis in a mute swan. Additional infectious diagnoses detected in less than 3% of all cases (actinobacillosis, avian influenza, avian tuberculosis, Avipoxvirus, circovirosis, clostridiosis, colibacillosis, ectoparasitosis, gallibacteriosis, herpesvirosis, knemidokoptiasis, unclassified mycosis, unclassified septicaemia) were grouped as “miscellaneous” and are detailed in Figure 4 and S4 Table.

**Figure 4:**
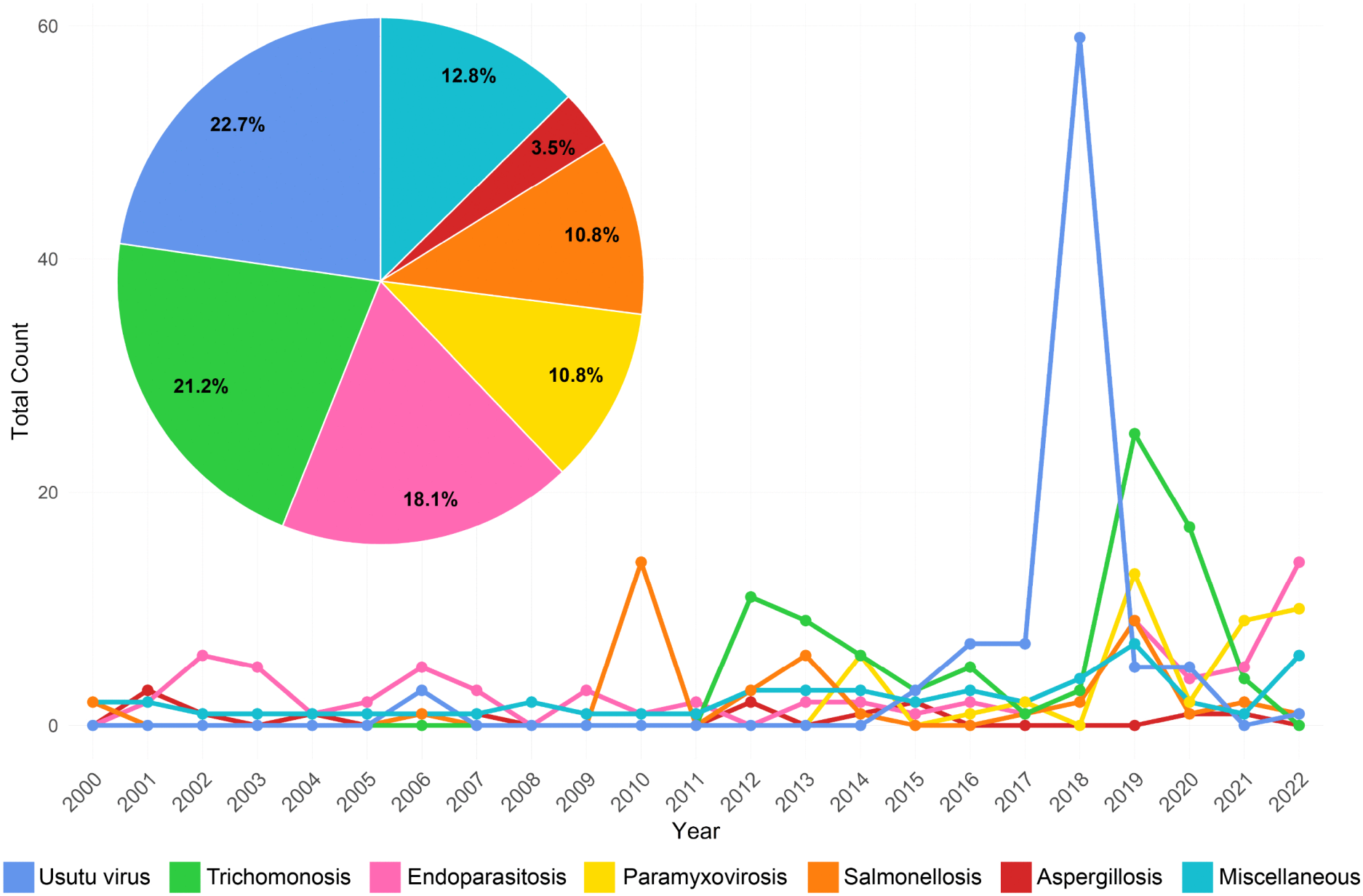
Infectious diseases diagnosed in free-ranging wild birds submitted to the Institute for Fish and Wildlife Health 2000–2022. Endoparasitosis entails Avian malaria, capillariosis, coccidiosis, Avian trypanosomiasis and other endoparasitosis. The category “miscellaneous” includes diagnoses detected in less than 3% of all cases (actinobacillosis, avian influenza, avian tuberculosis, Avipoxvirus, circovirosis, clostridiosis, colibacillosis, ectoparasitosis, gallibacteriosis, herpesvirosis, knemidokoptiasis, unclassified mycosis, unclassified septicaemia).

#### 3.2.2 Non-specific Inflammation

In 110 cases (9% of all primary diagnoses), moderate to severe inflammatory lesions were present but not specific aetiological agent could be identified. The most frequent pattern was multisystemic inflammation affecting more than two organs (n=23; 21%).

#### 3.2.3 Non-infectious diseases

Trauma was the most common non-infectious disease as primary diagnosis, accounting for 328 cases overall (26%). Trauma represented 34% of primary diagnoses in both spring and autumn and was particularly frequent in raptors (33% of diagnoses), wading birds (31%), and waterbirds (29%).

These included non-specific blunt or sharp traumas (n=243, in various bird species), predation (n=37, in various bird species), poaching-related trauma (n=30; mainly gunshots, affecting corvids, herons, pigeons, raptors and waterbirds), electrocution following collisions with power lines (n=11, mainly raptors and white storks), inter- and intraspecific aggression (n=5, four raptors and one pigeon) and traumatic foreign bodies (n=5; e.g. fishhooks, raptors and waterbirds). Notably, cases where trauma likely resulted from a reported weakening underlying condition were not included in this count.

Intoxications accounted for 108 cases (9%). Detected toxic agents included pesticides (carbamates, chloralose, organophosphates), pharmaceuticals (barbiturates and non-steroidal anti-inflammatory drugs), and heavy metals (lead and copper). The most frequently identified substances were carbamates (n=28), barbiturates (n=21) and chloralose (n=18). Raptors, particularly common buzzards and red kites (*Milvus milvus*), were the bird group most often affected (n=67; 18% of all raptor submissions). In 27 cases with intoxicated raptors, toxic baits or baited pigeons were detected near the raptor carcass (suggesting deliberate poisoning). Pigeons were mainly positive for chloralose, barbiturates and anticoagulant rodenticides. Among songbirds, most intoxication cases occurred in corvids (n=19/21). Waterbirds were primarily affected by heavy metal intoxication. Intoxication was most frequent in spring (n=44; 41% of intoxication cases), mainly due to raptor cases (n=36). The increases observed in 2010 and 2016 were attributable to a few cluster events involving multiple birds from the same location.

Neoplasia was diagnosed rarely as primary diagnosis (n=10; 1%) and affected five raptors, two songbirds and three waterbirds. The most frequent neoplasia types were lymphoid round cell tumours (n=4) and adenocarcinomas (n=3). Testing for retroviruses was not performed in any of the cases.

### 3.3 Syndromes

A total of 29 syndromes (9 behavioural and 20 physical syndromes) were defined, together with a category for cases with “no syndrome assigned” (Tab 1). Up to three behaviour and up to six physical syndromes were assigned to the same case. The number of cases per syndrome varied, ranging from 1 to 418, with a median of 31.5 cases per syndrome. The most frequently reported behavioural syndrome was *weakness* (n=227; 18%), followed by *neurological signs* (n=107; 9%). Less frequent syndromes included *inability to fly* (n=57; 5%), *abnormal respiration* (n=34; 3%), and *crash* (n=19; 2%).

Amongst the 20 physical syndromes, one third (n=418; 33%) of the examined birds were *emaciated*. Syndromes associated to trauma such as *visible blood* (n=301, 24%), *injury* (n=194; 16%) and *fracture* (n=143, 11%) were also commonly reported. A high number of birds (n=271; 22%) presented with syndromes associated to plumage alterations (e.g. stained feathers, fluffed-up appearance). A quarter of all birds (n=285; 23%) were listed with “no syndrome assigned” since no clinical signs were reported and were unremarkable during external examination.

#### 3.3.1 Syndrome-diagnosis patterns

Associations between syndromes and diagnoses (sum of primary and secondary diagnosis) are visualised in Figure 5.

**Figure 5:**
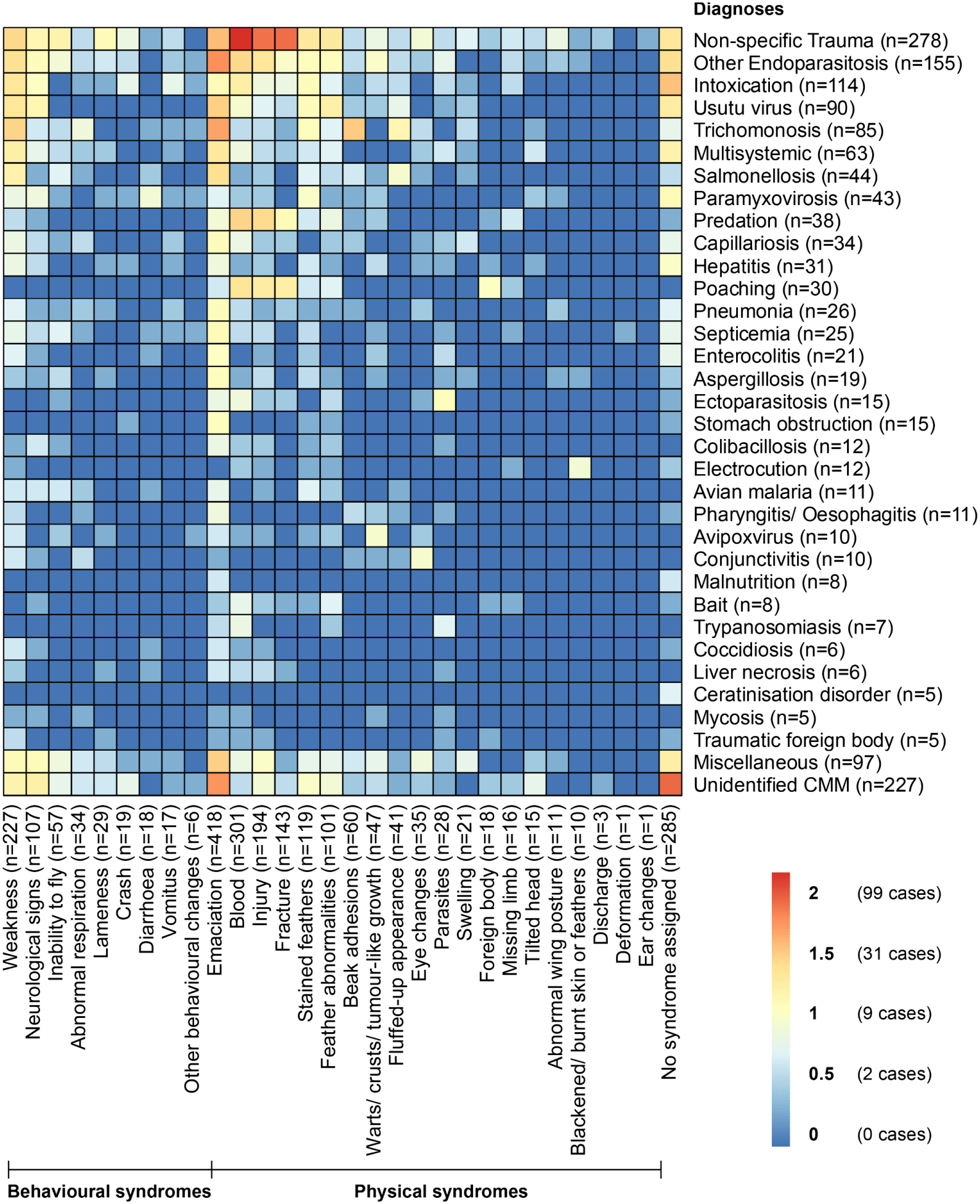
Heat map illustrating the frequencies of associations between syndromes and diagnoses (primary and secondary). Absolute case numbers of each association are presented on a logarithmic scale, using log₁₀(n+1) to accommodate zero values and improve visualisation across the range of case numbers. Higher frequencies are shown in warmer colours (red) and lower frequencies in colder colours (blue). Defined syndromes, separated into behavioural and physical syndromes are listed along the x-axis in descending order of frequency from left to right ending with “No syndrome assigned”. On the y-axis, diagnoses with more than 5 cases are listed in descending order from top to bottom (excluding “unidentified cause of morbidity and mortality” and “miscellaneous”, which are placed separately). Diagnoses with fewer than 5 cases are grouped under “miscellaneous”. Absence of syndrome-diagnosis association is indicated by dark blue. The most frequent combination, “non-specific trauma” and “blood,” which occurs 164 times, is displayed in dark red. Colours represent absolute case numbers on a logarithmic scale. Therefore, the same colour intensity does not necessarily indicate the same strength of association across different rows or columns. To identify the most frequent association for a particular diagnosis or syndrome, colours should be compared within the corresponding row or column. The warmest colour in each row or column indicates the most frequent association within that group.

*Weakness,* the most frequent behavioural syndrome, occurred across multiple diagnoses and was most recorded in birds with trichomonosis and non-specific trauma, but also in cases of endoparasitosis, intoxication, Usutu virus infections, salmonellosis and multisystemic inflammatory processes. *Neurological signs* were likewise associated with several diagnoses, particularly trauma, Usutu virus infections, intoxication, endoparasitosis and pigeon paramyxovirosis. Other behavioural syndromes were less frequent and showed narrow distributions, such as *abnormal respiration* in trichomonosis and *diarrhoea* in pigeon paramyxovirosis.

Among physical syndromes, *emaciation* was associated with a broad range of diagnoses and occurred most often in birds with trichomonosis, Usutu virus, salmonellosis or endoparasitosis. *Blood*, *injury* and *fracture* were most frequently recorded in trauma-related diagnoses (non-specific trauma, poaching, predation). More distinct syndrome-diagnosis-associations included *beak adhesions* and *fluffed-up appearance* in trichomonosis, *masses/crusts/tumour-like growth* in Avipox, *eye changes* with non-specific conjunctivitis, *foreign body* in poaching-related trauma cases, and *blackened/burnt skin or feathers* in electrocution cases. Visualisation of associations between syndromes and primary diagnoses only, can be found within the supplementals (S6 Figure), but association did not change significantly.

##### Bird group-specific syndrome patterns

To assess syndrome pattern across bird groups, four syndromes were selected in pigeons, raptors, songbirds and waterbirds: weakness, blood, neurological signs, and masses/crust-like growths (Fig 6). These syndromes were chosen because they were either frequently recorded across groups or potentially linked to specific diagnoses.

**Figure 6:**
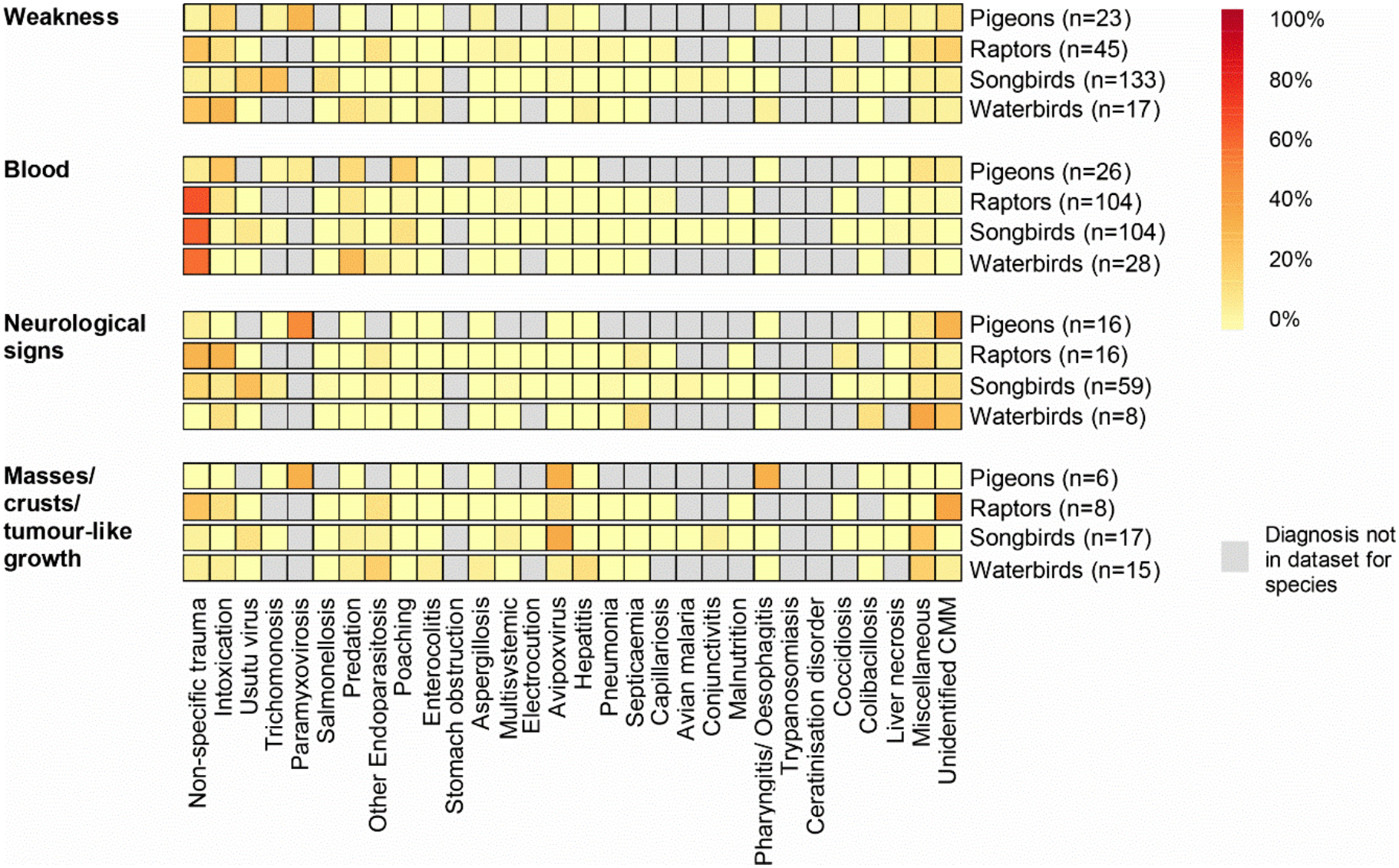
Heat map showing four selected syndromes (weakness, blood, neurological signs, masses/crusts/tumour-like growth) across the four most common bird groups (pigeons, raptors, songbirds, waterbirds). Bird group-specific associations between syndromes and diagnoses are displayed in percentage of birds that displayed the respective syndrome within a diagnosis. A colour gradient is used to represent these percentages, ranging from yellow for lower values (0%) to red for higher values (100%). The most frequent combination for the syndrome “blood” is displayed in dark red, meaning that approximately 70% of birds (except pigeons) presented with “non-specific trauma”. The absence of any syndrome-diagnosis combination (0%) is marked by light yellow. When the diagnosis is not listed in the in the dataset for a specific bird group, it is indicated in grey.

*Weakness* was most frequently associated with paramyxovirosis in pigeons (n=7; 30%), non-specific trauma in raptors (n=12; 30%), trichomonosis in songbirds (n=34; 30%), and intoxication in waterbirds (n=6; 30%). Additional associations included intoxication in pigeons (n=4; 20%), intoxication and endoparasitosis in raptors (n=6 each; 15%), Usutu virus infection (n=25; 20%) and salmonellosis (n=17; 10%) in songbirds, and non-specific trauma in waterbirds (n=4; 20%). *Visible blood* was associated mainly with non-specific trauma (70%) across bird groups, except in pigeons, where it was also repeatedly observed in intoxication (n=6; 30%) and poaching-related trauma cases (n=5; 20%). *Neurological signs* were most linked to paramyxovirosis in pigeons (n=8; 50%), intoxication and trauma in raptors (n=5 each; 30%), and Usutu virus infection (n=16; 30%) and trauma (n=10; 20%) in songbirds. In *waterbirds*, *neurological signs* were uncommon. *Masses, crusts or tumour-like growths* were most frequently associated with avian pox in pigeons and songbirds (30%), whereas in raptors they were observed mainly in trauma cases (n=2; 20%) and less often with avian pox (n=1; 10%).

Several of the selected syndromes were also observed in cases classified as unidentified CMM or miscellaneous diagnoses.

### 3.4 Stakeholder-Based Evaluation of Syndrome Definitions

The stakeholder workshop identified several requirements and challenges for the successful implementation of a participatory syndrome-based monitoring system. Participants emphasised the importance of a user-friendly reporting system that is intuitive for both experts and non-experts, provides multilingual options, supports app-based reporting with offline functionality, and enables simple and time-efficient data entry using clear and standardised terminology. Regarding the proposed syndromes, the assignment of physical syndromes to anatomical regions was considered intuitive and user-friendly. However, the number and level of specificity of the proposed syndromes were regarded as overly complex, particularly for non-experts. Based on stakeholder feedback, the syndrome catalogue was substantially simplified and adapted for practical field use (Table S7). In collaboration with relevant stakeholders, the revised catalogue was subsequently integrated into the internationally available, multilingual ornitho.ch platform through its web-based mortality reporting tool [20]. Participants also highlighted the need for feedback mechanisms, including guidance on how to proceed after detecting sick or injured animals. Key challenges included interoperability and data exchange between existing systems, clear allocation of roles and responsibilities among authorities, experts, and the public, as well as transparency regarding data storage and data protection.

From a broader perspective, the proposed syndromic approach was considered valuable for providing relevant surveillance information through tools such as dashboards and risk maps. Such information could facilitate the timely detection of disease outbreaks and unusual events, while supporting decision-making for wildlife management and population monitoring.

## 4. Discussion

### 4.1 Post-mortem diagnoses and overview of Causes of Mortality and Morbidity

This study provides an overview of causes of morbidities and mortalities observed in free-ranging wild birds in Switzerland. The dataset covers a 22-year period and comprises cases submitted to the FIWI within the framework of the Swiss GWHS and its role as a competence centre for wildlife health.

#### 4.1.1 Bird submission: species diversity, spatial distribution and seasonality

Bird submissions to the FIWI are influenced by multiple interacting factors, including geographic location, disease dynamics and species ecology (e.g. habitat, migration), as well as submitters’ disease awareness, professional background and interests. These factors introduce inherent biases that affect both species representation and diagnosed cause of morbidity and mortality (CMM) and thus reflect previously identified limitations of the Swiss GWHS [22].

Submissions originated predominantly from densely populated areas of the Swiss Plateau, particularly in and around larger cities, likely reflecting not only higher carcass detection rates but also greater public awareness and motivation to submit dead birds for investigation. Proximity to the FIWI in Bern and the presence of larger wildlife rehabilitation centres in Bern and Lucerne likely contributed to spatial clustering of submissions due to stronger professional networks, ease of carcass submission, and greater awareness of bird health. Furthermore, human population density likely played a dual role by increasing both anthropogenic causes of death and the probability of carcass detection and reporting compared to remote regions [66,67].

Overall, fewer than half of the 210 bird species breeding in Switzerland (88/210) were represented in the dataset [68]. Common and urban-associated bird groups, such as pigeons, songbirds (e.g. Eurasian blackbird, carrion crows (*Corvus corone*)), and raptors (e.g. common buzzard, red kites) are comparatively well represented in this dataset [69]. In contrast species inhabiting more remote Alpine regions were underrepresented, irrespective of their abundance and conservation status. This included rare species such as the bearded vulture (*Gypaetus barbatus*) and black grouse (*Lyrurus tetrix),* as well as common Alpine species such as Alpine chough or white-winged snowfinches (*Montifringilla nivalis*). Similarly, species occupying structurally dense habitats (e.g. forests or reed beds) were less frequently detected, as carcass detection is inherently more difficult. Finally, migratory species that only pass through Switzerland or occur seasonally for breeding, such as the Alpine swift, were likewise rarely represented and only during respective season.

However, these patterns were not consistent across species. For example, the widespread house sparrow (*Passer domesticus*) or hunted birds including cormorants (*Phalacrocorax carbo)* and ducks were underrepresented despite being common. Conversely, the golden eagle (*Aquila chrysaetos*), a species occurring naturally at low population densities, was more frequently submitted, likely reflecting existing species-specific population monitoring programs [70]. Temporal variation in submissions was also influenced by targeted research or conservation initiatives focusing on specific species during defined periods, including red kites since 2015 and white storks between 2000 and 2003 [71].

Species-specific disease outbreaks further contributed to an increase of submissions of species, such as increased submissions of Eurasian siskins during salmonellosis outbreaks from 2010 to 2013 [29,72] and elevated numbers of Eurasian blackbirds associated with Usutu virus activity in 2016-2020 [32].

More broadly, growing public and professional awareness of avian diseases and their causative pathogens, including Usutu virus, *Suttonella ornithocola*, and avian influenza has likely contributed to an overall increase in bird submissions in recent years, particularly for passerines after 2018 [22,32,73]. This heightened awareness may have amplified both geographic clustering and species-specific reporting patterns.

The seasonal increase in submission rates of juvenile birds in spring and summer is primarily attributed to the breeding season. During this period, increased juvenile mortality and greater detectability of weakened or fallen fledglings likely contribute to elevated submission rates.

#### 4.1.2 Primary post-mortem diagnosis

Overall, one-third of the birds examined at the FIWI were diagnosed with an infectious disease, followed by trauma and intoxication as the most frequent primary CMM. However, this varied highly between the bird groups considered. While infectious diseases primarily affected songbirds and pigeons, trauma was the most frequent primary diagnosis in raptors, followed by intoxication.

The frequency of infectious disease diagnoses was largely driven by spatially and temporally clustered disease outbreaks. Notably, the Usutu virus outbreak in 2018 accounted [32] for nearly one quarter of all infectious disease cases. This high proportion of Usutu virus infections reflects the national and European wide outbreak in the summer of 2018 in songbirds, particularly black birds, and few other non-passerine species [74]. Interestingly, after a local outbreak in Zurich, Switzerland, in 2006, primarily affecting house sparrows [75], Usutu virus was not detected in our dataset until 2016. Although dozens of captive and wild birds died in 2006, the birds were not submitted to the GHWS at the FIWI, and therefore the outbreak was not recorded as a major event in this dataset. Despite being a mosquito-borne virus, Usutu virus was detected throughout all seasons at the FIWI. This might reflect delayed mortality, persistent infections or prolonged activities of vectors in milder autumns and winters [76].

In contrast, diseases such as paramyxovirosis, trichomonosis, salmonellosis and trypanosomiasis mainly resulted from recurrent or sporadic local outbreaks over the years, whereas diseases like aspergillosis or endoparasitosis typically occurred in individual, non-connected cases [77].

Consistent with previous studies, trichomonosis and salmonellosis were frequently linked to clusters of sick and dead birds - particularly sparrows and finches - around feeding stations, mainly in colder months [30,78–80]. Notably, salmonellosis diagnosed in Eurasian siskins in 2010 was partially attributed to unusual colder temperatures and a large population increase [29] and pose a spillover risk to domestic animals or humans [29,30,81,82]. In contrast, trichomonosis does not pose a health risk to mammals but can cause severe outbreaks in finches, as reported in several countries and reflected by the mortality peaks observed in 2012 and 2019/2020 in greenfinches and chaffinches [83,84]. The underrepresentation of other typically susceptible avian groups like pigeons and raptors suggests that these events were most likely caused by a finch-specific strain of *Trichomonas gallinae* [26].

A diagnosis largely restricted to a single bird group was paramyxovirosis in pigeons during the colder months, suggesting a potential temperature influence on virus transmission and disease development [85]. Meanwhile, outbreaks of avian influenza, such as the one in the winter of 2022 [86], were not evident in this dataset as birds tested for avian influenza were not part of the GWHS-dataset, but surely increased awareness as well.

Finally, the GWHS allowed to detect infectious diseases rarely or not previously reported in free-ranging wild birds: tetanus (*Clostridium tetani*) in an Alpine chough, circovirosis in a Eurasian nuthatch, actinobacillosis in a mute swan, and an outbreak of an emerging avian trypanosomiasis in Alpine swifts [87].

Traumatic injuries accounted for the most common non-infectious CMM, consistent with other studies [88,89]. Notably, this proportion was even higher in this dataset since traumatic injuries were sometimes only listed as secondary diagnoses and thus not included in the count of primary diagnoses. Particularly, raptors were frequently diagnosed with traumas, especially blunt trauma due to collisions. Despite our data not giving hints on the collision object, such are commonly associated with anthropogenic hazards such as road traffic, windows or wind power plants [90,91], likely due to their behaviour and habitats in densely populated areas. Furthermore, the higher prevalence of blunt traumas in spring and autumn may be attributed to higher activity during migration and breeding season. Other traumas such as gunshot wounds, foreign bodies and electrocution were rarer in the dataset but again have an anthropogenic origin.

Intoxication was the third most common cause of mortality and morbidity in this dataset. Like trauma, intoxications were mostly reported in raptors. Observed peaks in 2010 and 2016 were attributable to a small number of high-impact events with multiple birds intoxicated, likely a result of the simultaneous feeding on one carcass. The increase in diagnosed intoxication cases from 2017 onwards likely reflects greater awareness among submitters following highly publicised poisoning incidents, increased diagnostic attention at the FIWI, and secondary poisoning of raptors associated with documented attempts to poison recolonising wolves [92,93]. Although not new, intoxication—accidental or intentional—remains a persistent CMM among free-ranging raptors in Switzerland and surrounding countries [94]. As is typical for free-ranging wildlife species, mortalities associated to neoplastic processes were rare [33,91].

However, it is noteworthy that the dataset does not distinguish between sporadic cases and clusters of submissions associated with the same disease event. Consequently, outbreaks from which multiple birds were submitted may disproportionately influence the frequency of specific diagnoses. This limitation is particularly evident with infectious diseases or intoxications, where high submission numbers stem from multiple animals that are spatiotemporally linked.

Overall, this dataset offers an overview of causes of morbidity and mortality of free-ranging, wild birds in Switzerland. The long-term collection of post-mortem investigation data provides valuable insights into disease dynamics over time. It highlights how systematic post-mortem investigations can contribute to the identification and interpretation of temporal trends of diseases. Nevertheless, the various limitations in the interpretation of the data reported in this study, highlight once more the challenges of the current GWHS regarding the geographical and species coverage, disease awareness and resource limitations [22]. This underscores the need to implement new approaches to more comprehensively detect and monitoring wildlife health threats.

### 4.2 Syndromes

We explored the potential of a syndromic surveillance system as a complementary monitoring tool for reporting sick or dead birds in the field. At this end, we established a catalogue of 29 syndromes divided into behavioural syndromes observed in sick birds found alive, and physical syndromes reported as external findings in addition to “no syndrome assigned”. Syndromes were designed to be observable and reportable in field settings by both experts and lay people and potentially associated with diagnosed diseases of free-ranging wild birds in Switzerland.

The dataset revealed both non-specific and disease-specific syndromes when assessing associations between syndromes and diagnoses. Non-specific syndromes, such as *weakness*, *fluffed-up appearance* and *emaciation* amongst others, were either linked to multiple diagnoses or did not show any obvious associations to any of them. This likely reflects limited diagnostic specificity, particularly for general signs such as weakness and emaciation.

Unsurprisingly, other syndrome-diagnoses associations were considered strong (*Visible blood, fractures or injuries* were strongly linked to trauma and *masses/crusts/tumour-like growth* with Avipox) or plausible (*burnt skin/feathers* due to electrocution, *eye changes* with conjunctivitis). Associations between syndromes and diagnoses became more evident once bird group specificity and combinations of syndromes were considered.

For example, songbirds affected with salmonellosis and trichomonosis exhibited typically non-specific syndromes such as *fluffed-up appearance* and *weakness,* as reported elsewhere [80,95]. However, trichomonosis was additionally linked with more specific syndromes, including *beak adhesions* and *abnormal respiration,* likely due to the severe local pharyngitis and oesophagitis impairing breathing and food intake [96]. These signs were not observed in cases of salmonellosis, since its course is more acute and therefore mortality may occur before these clinical signs develop.

Bird group-specificity of syndromes was further evident in *neurological signs*. Songbirds, particularly Eurasian blackbirds, with Usutu virus infection were observed exhibiting *neurological signs* (ataxia, convulsions, incoordination), as previously reported [75]. In feral pigeons, neurological signs were mainly associated with paramyxovirosis, particularly when accompanied by diarrhoea and found in urban settings [85]. Finally, in raptors *neurological signs* were linked with trauma and intoxication. Interestingly, both are the most common diagnoses in raptors making both important differential diagnoses when a neurological raptor is observed. Nevertheless, it does not rule out the existence of infectious differential diagnoses causing neurological signs such as West Nile virus.

Thus, while syndromes by definition are not diagnostic on their own, they provide useful information on disease occurrence. If interpreted in combination with species affected, seasonal patterns and location specific factors (e.g. feedings station, urban setting), they can help identifying disease pattern.

In our dataset, we defined the syndromes retrospectively based on post-mortem investigation records of bird carcasses submitted the FIWI. This approach introduces some biases in both the types and numbers of syndromes recorded. First, not all syndromes occurring in free-ranging wild birds are likely captured in the dataset. For instance, cases of avian influenza are underrepresented, limiting the ability to link this disease to specific syndromes. Additionally, many syndromes were assigned to broad categories such as “unidentified CMM” or “miscellaneous,” reflecting either low diagnostic specificity or in the former, the fact that a disease had not yet been identified. Second, case histories of the birds might be imprecise or even incomplete, since they relied on third-party observations. As a result, behavioural abnormalities were potentially not reported, introducing variability and limited accuracy for the syndrome definition. Additionally, many birds were found dead, so behavioural signs, which can be critical for identifying certain diseases (e.g. Usutu virus or intoxication), were frequently missing. Lastly, the small number of cases for certain diagnoses or syndromes further limits the interpretation of specific associations. For instance, the occurrence of *masses/crusts/tumour-like growth* in only six pigeons makes it difficult to draw reliable conclusions about a potential link to Avipox in this particular bird group, although an overall association with this disease was observed.

The dataset also points out, that a definitive diagnosis should never rely solely on observed syndromes, illustrated by the syndrome *visible blood.* Despite being strongly linked with trauma, it was also linked with other diagnoses, notably intoxication and Usutu virus infection. One possible explanation is that sick or intoxicated birds are more likely to be preyed upon or involved in accidents due to their weakened state. This observation also highlights, that the presence of traumatic gross lesions as the apparent cause of mortality should not preclude histopathology and/or further ancillary testing to identify potential underlying diseases.

Nevertheless, the proposed syndromes form a basis for developing a participatory online reporting system, offering an accessible and cost-effective method to detect and report sick, injured or dead animals in the field [22,97]. By using non-medical terminology, syndromes can be reported by both experts and lay persons, increasing participation and thus the quantity of reports. Broader participation could be particularly valuable for enhancing coverage in remote areas and across a wider range of species reducing gaps for rare species or those not routinely targeted by surveillance [14]. This can especially be used in birds, as both professional and amateur ornithologists often support scientific research and population monitoring programmes. This low-cost resource could be extended to health surveillance, if monitoring applications incorporate features to report sick and dead animals as already done [20].

### 4.3 Towards a Participatory Syndromic Surveillance System for Switzerland

Our findings highlight the potential benefits, limitations and stakeholder requirements of a more comprehensive syndromic surveillance approach in Switzerland, which could complement existing surveillance structures and facilitate more integrated and timely wildlife health monitoring.

This study explored the potential of such approach focusing on free-ranging wild birds as a model taxon and participatory data collection as a central component. Participatory surveillance can enable broad and cost-effective collection of health-related observations across large geographical areas and diverse taxa [97], thereby extending surveillance beyond established professional reporting networks. At the same time, the involvement of non-health professionals introduces challenges related to data quality, terminology, and interpretation [98]. Syndromic surveillance therefore needs to be tailored to the specific surveillance context, considering national particularities, appropriate nomenclature, and the intended contributors, including both professionals and non-experts.

The development and stakeholder evaluation of the syndrome catalogue, together with its implementation within the existing international reporting ornithon.ch-platform [20], represent important first steps towards such a participatory syndromic surveillance system in Switzerland and beyond. However, implementation of a comprehensive and operational system requires several additional components. Based on our findings and the stakeholder workshop, we identified the following key steps for implementation (Fig 7).

**Figure 7:**
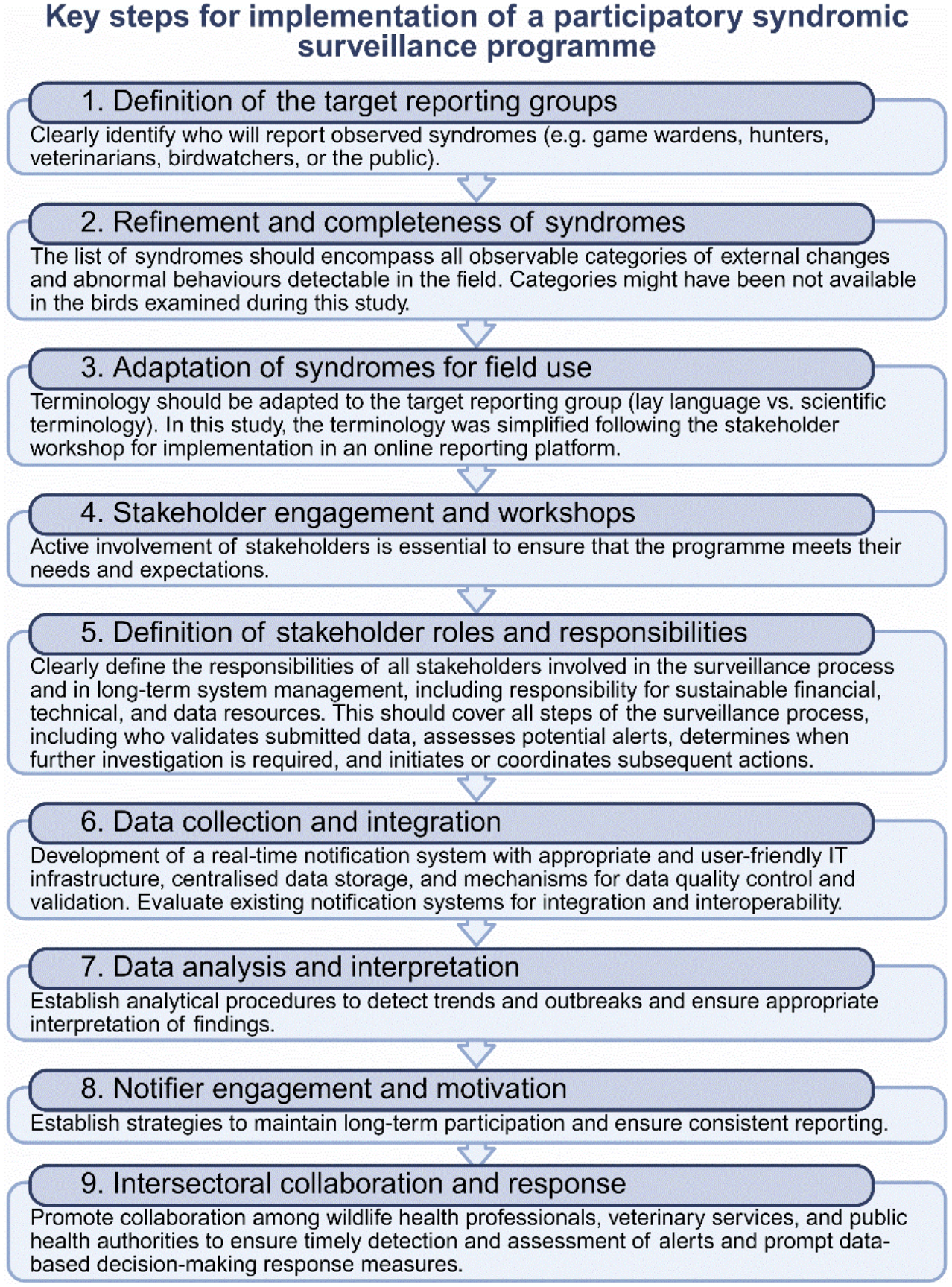
Identified Key steps for implementation of a participatory syndromic surveillance programme.

## 5. Conclusion

This study provides a long-term overview of morbidity and mortality patterns in free-ranging birds in Switzerland based on 22 years of GWHS data. The findings highlight both the value of systemic post-mortem investigations and the limitations of the current surveillance system, particularly regarding taxonomic coverage, geographical coverage, and reliance on opportunistic submissions. Assessment of primary post-mortem diagnoses in wild birds and their association with syndromes revealed associations between certain syndromes and specific diagnoses whereas other syndromes showed limited diagnostic specificity.

Syndromic surveillance should therefore be considered as a complementary tool within an integrated WHS framework that combines post-mortem data, targeted investigations, and population monitoring. Participatory syndromic surveillance offers a resource-efficient opportunity to enhance early detection by improving spatial and taxonomic coverage, facilitating the identification of disease clusters, and supporting the prioritisation of cases for further investigation. Its successful implementation will depend on careful system design, validation, and integration with existing surveillance structures. Beyond wild birds, this approach may also be applicable to other wildlife taxa.

## 6. Acknowledgments

We gratefully acknowledge all individuals, institutions and authorities that have supported the development and continuation of the wildlife health surveillance program at the institute for Fish and Wildlife Health, University of Bern throughout the study period. In particular, game wardens, hunters, biologists and veterinarians that submitted bird carcasses to the FIWI and all the veterinarians that performed and supervised post-mortem examinations and ancillary examinations at the University of Bern and other institutions. Additionally, we also thank Laure Vancauwenberghe and Carlos Vivar Rios from the Swiss Data Science Center, EPFL, Lausanne, for their engaged collaboration, innovative ideas, and contribution to the development of a prototype reporting tool. And finally we thank all participants of the stakeholder workshop for their inputs, regarding the potential of an participatory syndromic Surveillance effort.

