## Supplemental Material for "Towards a Syndromic Approach: Evaluating General Health Surveillance Data from Free-ranging Wild Birds in Switzerland"

### 1. Supporting information

#### 1.1 S1 Table

| **Ancillary analyses** | | **Laboratory** |
|---|---|---|
| Parasitological examinations | | Institute of Parasitology, Vetsuisse Faculty, University of Bern, Switzerland |
| Bacteriological examinations | | Institute of Bacteriology, Vetsuisse Faculty, University of Bern, Switzerland |
| Toxicological analyses | | Laboratoire de Toxicologie, École Nationale Vétérinaire de Lyon in Lyon, France<br>Department of Forensic Toxicology and Chemistry, Institute of Forensic Medicine, University of Bern, Switzerland<br>Institute of Pharmacology, Toxicology and Pharmacy, Veterinary Faculty, Ludwig-Maximilians University of Munich, Germany |
| Virological examinations | Usutu virus | Institute for Fish and Wildlife Health, Vetsuisse Faculty, Universitiy of Bern, Switzerland [32] |
| | West Nile virus | Institute for Fish and Wildlife Health, Vetsuisse Faculty, Universitiy of Bern, Switzerlan [99] |
| | Herpesvirales | Institute for Fish and Wildlife Health, Vetsuisse Faculty, Universitiy of Bern, Switzerlan [100] |
| | Avian influenza and avian Orthoavulavirus 1 | Section for Poultry and Rabbit Diseases, Institute for Food Safety and Hygiene, Vetsuisse Faculty, University of Zurich, Switzerland |
| | Reovirus | Laboklin, Basel, Switzerland |

**S1 Table**: Ancillary analyses and their corresponding laboratories where testing was performed. For analyses conducted in-house, the corresponding testing protocols are provided within the reference of the main manuscript.

#### 1.2 S2 Table

| **Categorisation** | **Original data**[1] | **Categorised data**[2] | **Details** |
|---|---|---|---|
| **Animal signalment** | | | |
| Bird species | X | | According to reports |
| Bird group | | X | Categorisation of bird species into non-taxonomic bird-groups based on taxonomic and ecological criteria: pigeons, raptors, songbirds, swifts, wading birds, waterbirds and other |
| Age | | X | Categorisation based on body size and plumage into juvenile (juvenile plumage, juvenile size), subadult (juvenile plumage, adult size,) and adult (adult plumage, adult size) |
| Sex | X | | According to reports |
| **Carcass discovery details** | | | |
| Date of discovery | X | | According to reports |
| Year | | X | Year of carcass discovery based on date of carcass discovery |

| | | | |
| --- | --- | --- | --- |
| Season | | X | Date of carcass discovery assigned to the four seasons: winter (December–February), spring (March–May), summer (June–August), or autumn (September–November) |
| Localisation | X | X | National coordinates (CH1903+/LV95) reported in reports or inferred from the closest reported toponym or village derived from Swiss Federal Office of Topography (swisstopo) dataset [101] |
| Circumstance of death | X | | Animal found dead, culled or euthanised |
| Case history | X | | Information (free text) provided by the submitter such as observed clinical signs or additional information in the field |
| Additional carcass discovery details | | X | Free text notes of additional observation in the field (e.g. power line or bird feeding station in proximity) based on case history |
| Multiple animals affected | | X | Categorisation into Yes (multiple animals affected in the field) or NO (only individual affected) based on case history indicated as Yes/No |
| **Post-mortem investigation data** | | | |
| Case number of FIWI | X | | Internal individual case number based on the laboratory information management system |
| Macroscopic description | X | | Macroscopical description (free text) of the bird carcass examined |
| Nutritional state | | X | Assigned to scale 0–5 based on described presence of subcutaneous, visceral and epicardial fat as well as the pectoral musculature within the macroscopic finding |
| Morphological diagnosis | X | | Morphological diagnoses (free text) derived from the final interpretation of described gross and histopathological findings as well as ancillary testing based on the responsible pathologists/ examiners assessment |
| Ancillary test results | X | | Any ancillary test result (e.g. parasitological, virological or bacteriological examinations). |
| Primary diagnosis | | X | Based on the record information available (morphological diagnosis, nutritional state ancillary testing), a primary diagnosis of the cause of morbidity and mortality (CMM) was defined and further categorised into infection, trauma, neoplasia, unspecific inflammation, miscellaneous or unidentified CMM if no diagnosis could be reached |
| Secondary diagnosis | | X | A secondary diagnosis was recorded if further relevant findings were reported, using the same categorisation as the primary diagnosis. |

**S2 Table**: Detailed overview of the data extracted from the post-mortem investigation records of the Institute for Fish and Wildlife Health from birds submitted between 2000 and 2022. [1]Original data were imported directly from records without further modifications. [2]Categorised data was generated by grouping, harmonisation, or summarisation of the original record data for the purpose of this study

### 1.3 S3 Table

| **Bird Group** | **Order/ Family** | **Species** | ***Scientific name*** | **Number** | **Percentage (%)** |
| --- | --- | --- | --- | --- | --- |
| **Pigeons** (n=109; 9 %) | Columbiformes | Collared dove | *Streptopelia decaocto* | 6 | 0.5 |
| | | Feral/ Rock pigeon | *Columba livia* | 99 | 7.9 |
| | | Wood pigeon | *Columba palumbus* | 4 | 0.3 |
| **Raptors** (n=372; 30 %) | Accipitriformes | Bearded vulture | *Gypaetus barbatus* | 4 | 0.3 |
| | | Black kite | *Milvus migrans* | 5 | 0.4 |
| | | Cinereous vulture | *Aegypius monachus* | 1 | 0.1 |
| | | Common Buzzard | *Buteo buteo* | 110 | 8.8 |
| | | Eurasian goshawk | *Accipiter gentilis* | 9 | 0.7 |
| | | Eurasian griffon vulture | *Gyps fulvus* | 2 | 0.2 |
| | | Eurasian hobby | *Falco subbuteo* | 2 | 0.2 |
| | | Eurasian sparrowhawk | *Accipiter nisus* | 15 | 1.2 |
| | | European honey buzzard | *Pernis apivorus* | 1 | 0.1 |
| | | Golden eagle | *Aquila chrysaetos* | 44 | 3.5 |
| | | Lesser spotted eagle | *Clanga pomarina* | 1 | 0.1 |
| | | Red Kite | *Milvus milvus* | 80 | 6.4 |
| | Falconiformes | Common kestrel | *Falco tinnunculus* | 24 | 1.9 |
| | | Peregrine falcon | *Falco peregrinus* | 23 | 1.8 |
| | Strigiformes | Barn owl | *Tyto alba* | 12 | 1.0 |
| | | Eurasian eagle-owl | *Bubo bubo* | 24 | 1.9 |
| | | Little owl | *Athene noctua* | 2 | 0.2 |
| | | Long-eared owl | *Asio otus* | 2 | 0.2 |
| | | Tawny owl | *Strix aluco* | 11 | 0.9 |
| **Songbirds Passeriformes** (n=525; 42 %) | Corvidae | Alpine chough | *Pyrrhocorax graculus* | 7 | 0.6 |
| | | Carrion crow | *Corvus corone* | 87 | 6.9 |
| | | Common magpie | *Pica pica* | 7 | 0.6 |
| | | Common raven | *Corvus corax* | 3 | 0.2 |
| | | Eurasian Jay | *Garrulus glandarius* | 3 | 0.2 |
| | | Hooded crow | *Corvus cornix* | 1 | 0.1 |
| | | Jackdaw | *Corvus monedula* | 11 | 0.9 |
| | | Rook | *Corvus frugilegus* | 15 | 1.2 |

| | | | | | |
|---|---|---|---|---|---|
| | Fringillidae | Bullfinch | *Pyrrhula pyrrhula* | 2 | 0.2 |
| | | Chaffinch | *Fringilla coelebs* | 22 | 1.8 |
| | | Eurasian siskin | *Carduelis spinus* | 31 | 2.5 |
| | | Goldfinch | *Carduelis carduelis* | 18 | 1.5 |
| | | Greenfinch | *Chloris chloris* | 47 | 3.8 |
| | | Hawfinch | *Coccothraustes coccothraustes* | 2 | 0.2 |
| | | Serin | *Serinus serinus* | 2 | 0.2 |
| | Hirundidae | Barn swallow | *Hirundo rustica* | 2 | 0.2 |
| | | Western house martin | *Delichon urbicum* | 8 | 0.6 |
| | Paridae | Blue tit | *Cyanistes caeruleus* | 17 | 1.4 |
| | | Great tit | *Parus major* | 31 | 2.5 |
| | Passeridae | Eurasian tree sparrow | *Passer montanus* | 1 | 0.1 |
| | | House sparrow | *Passer domesticus* | 52 | 4.2 |
| | | White-winged snowfinch | *Montifringilla nivalis* | 6 | 0.5 |
| | Turdidae | Black bird | *Turdus merula* | 107 | 8.5 |
| | | Redwing | *Turdus iliacus* | 1 | 0.1 |
| | | Song thrush | *Turdus philomelos* | 3 | 0.2 |
| | Other Songbirds | Black redstart | *Phoenicurus ochruros* | 7 | 0.6 |
| | | Common starling | *Sturnus vulgaris* | 17 | 1.4 |
| | | Dunnock | *Prunella modularis* | 1 | 0.1 |
| | | Eurasian blackcap | *Sylvia atricapilla* | 2 | 0.2 |
| | | European pied flycatcher | *Ficedula hypoleuca* | 1 | 0.1 |
| | | European robin | *Erithacus rubecula* | 3 | 0.2 |
| | | Red-backed shrike | *Lanius collurio* | 1 | 0.1 |
| | | Wood nuthatch | *Sitta europaea* | 1 | 0.1 |
| | | Yellowhammer | *Emberiza citrinella* | 6 | 0.5 |
| **Swifts** (n=30; 2 %) | Apodiformes | Alpine swift | *Tachymarptis melba* | 12 | 1.0 |
| | | Common swift | *Apus apus* | 18 | 1.4 |
| **Wading birds** (n=71; 6 %) | Ciconiiformes | Black stork | *Ciconia nigra* | 1 | 0.1 |
| | | White Stork | *Ciconia ciconia* | 50 | 4.0 |
| | Pelecaniformes | Black-crowned night-heron | *Nycticorax nycticorax* | 1 | 0.1 |
| | | Great egret | *Ardea alba* | 1 | 0.1 |
| | | Grey heron | *Ardea cinerea* | 18 | 1.4 |

| | | | | | |
|---|---|---|---|---|---|
| **Waterbirds** (n=130; 10 %) | Anseriformes | Bar-headed goose | *Anser indicus* | 1 | 0.1 |
| | | Common merganser | *Mergus merganser* | 2 | 0.2 |
| | | Greylag goose | *Anser anser* | 1 | 0.1 |
| | | Mallard | *Anas platyrhynchos* | 28 | 2.2 |
| | | Mute Swan | *Cygnus olor* | 59 | 4.7 |
| | | Whooper swan | *Cygnus cygnus* | 2 | 0.2 |
| | Charadriiformes | Black-headed gull | *Larus ridibundus* | 6 | 0.5 |
| | | Caspian gull | *Larus cachinnans* | 1 | 0.1 |
| | | Eurasian Woodcock | *Scolopax rusticola* | 1 | 0.1 |
| | | Great skua | *Stercorarius skua* | 1 | 0.1 |
| | | Northern lapwing | *Vanellus vanellus* | 3 | 0.2 |
| | | Yellow-legged gull | *Larus michahellis* | 11 | 0.9 |
| | Gruiformes | Common coot | *Fulica atra* | 7 | 0.6 |
| | Podicipediformes | Great crested grebe | *Podiceps cristatus* | 4 | 0.3 |
| | Suliformes | Great cormorant | *Phalacrocorax carbo* | 3 | 0.2 |
| **Other birds** (n=15; 1 %) | Coraciiformes | Common kingfisher | *Alcedo atthis* | 2 | 0.2 |
| | Galliformes | Black grouse | *Lyrurus tetrix* | 1 | 0.1 |
| | | Capercaillie | *Tetrao urogallus* | 3 | 0.2 |
| | | Common pheasant | *Phasianus colchicus* | 1 | 0.1 |
| | | Grey partridge | *Perdix perdix* | 2 | 0.2 |
| | Piciformes | Eurasian wryneck | *Jynx torquilla* | 1 | 0.1 |
| | | European green woodpecker | *Picus viridis* | 2 | 0.2 |
| | | Great spotted woodpecker | *Dendrocops major* | 2 | 0.2 |
| | | Middle spotted woodpecker | *Dendrocopos medius* | 1 | 0.1 |
| **Total n=** | | | | 1252 | |

**S3 Table**: Number and percentage of all free-ranging wild bird carcasses (%) included in this study and submitted to the Institute for Fish and Wildlife Health from across Switzerland and the Principality of Liechtenstein between 2000 and 2022, classified into seven bird groups according to their taxonomic order and ecological criteria.

#### 1.4 S4 Table

| Diagnosis group | Diagnosis | | Aetiology | Primary diagnosis (count/%) | Secondary diagnosis (count/%) | Diagnosis total (count/%) | Affected species (total count) |
|---|---|---|---|---|---|---|---|
| **Infection**<br>n=586 | Bacterial | Salmonellosis | *Salmonella enterica subsp. enterica Typhimurium* | 43 / 3.4% | 1 / 0.3% | 44 / 2.7% | *12 sp.: Carduelis carduelis (1); Carduelis spinus (18); Chloris chloris (2); Ciconia ciconia (1); Cygnus olor (5); Dendrocops major (1); Larus michahellis (1); Montifringilla nivalis (3); Parus major (1); Passer domesticus (9); Pyrrhula pyrrhula (1); Tyto alba (1)* |
| | | Septicaemia | *Staphylococcus sp., Streptococcus sp., Pasteurella multocida* | 10 / 0.8% | 15 / 4.1% | 25 / 1.5% | *15 Arten: Anas platyrhynchos (1); Ardea cinerea (3); Buteo buteo (1); Carduelis carduelis (1); Carduelis spinus (5); Chloris chloris (1); Corvus corone (2); Dendrocopos medius (1); Dendrocops major (1); Falco subbuteo (1); Falco tinnunculus (1); Larus michahellis (3); Milvus milvus (1); Phalacrocorax carbo (1); Turdus merula (2)* |
| | | Colibacillosis | *Escherichia coli* | 8 / 0.6% | 4 / 1.1% | 12 / 0.7% | *9 sp.: Columba palumbus (1); Corvus corone (1); Corvus monedula (2); Cygnus olor (1); Falco tinnunculus (1); Lyrurus tetrix (1); Passer domesticus (2); Phalacrocorax carbo (1); Turdus merula (2)* |
| | | Clostridiosis | *Clostridium perfringens* | 4 / 0.3% | 0 / 0.0% | 4 / 0.2% | *2 sp.: Bubo bubo (1); Corvus corone (3)* |
| | | Avian tuberculosis | *Mycobacterium avium ssp. avium* | 3 / 0.2% | 0 / 0.0% | 3 / 0.2% | *1 sp.: Buteo buteo (3)* |
| | | Gallibacteriosis | *Gallibacterium anatis biovar haemolytica* | 2 / 0.2% | 0 / 0.0% | 2 / 0.1% | *1 sp.: Corvus frugilegus (2)* |
| | | Actinobacillosis | *Actinobacillus sp.* | 1 / 0.1% | 0 / 0.0% | 1 / 0.1% | *1 sp.: Cygnus olor (1)* |
| | | Tetanus | *Clostridium tetani* | 0 / 0.0% | 1 / 0.3% | 1 / 0.1% | *1 sp.: Pyrrhocorax graculus (1)* |

| | | | | | | | |
|---|---|---|---|---|---|---|---|
| Fungal | Aspergillosis | *Aspergillus sp., A. fumigatum* | | 14 / 1.1% | 5 / 1.4% | 19 / 1.2% | *9 sp.: Accipiter gentilis (1); Athene noctua (1); Buteo buteo (4); Ciconia ciconia (4); Columba livia (4); Corvus monedula (1); Cygnus olor (1); Larus michahellis (1); Turdus merula (2)* |
| | Mycosis | undefined fungal agent | | 5 / 0.4% | 0 / 0.0% | 5 / 0.3% | *4 sp.: Accipiter gentilis (1); Carduelis spinus (1); Columba livia (1); Parus major (2)* |
| | Macrorhabdiosis | *Macrorhabdus ornithogaster* | | 0 / 0.0% | 2 / 0.5% | 2 / 0.1% | *1 sp.: Carduelis spinus (2)* |
| | Candidiasis | *Candida sp.* | | 0 / 0.0% | 1 / 0.3% | 1 / 0.1% | *1 sp.: Carduelis spinus (1)* |
| Parasitical | Other Endoparasitosis | Gastrointestinal | *Acanthocephalus sp., Ascarida sp., Choanotaenia sp., Echinostomatida, Fillicollis anatis, Hymenolepis sp., Plagiorhynchus sp., Porrocaecum sp., Schistosoma sp., Spiruridae, Streptocara incognita, Strigeidae, Tetrameres sp.* | 41 / 3.3% | 114 / 31.3% | 155 / 9.6% | *43 sp.: Accipiter gentilis (1); Accipiter nisus (2); Anas platyrhynchos (4); Aquila chrysaetos (1); Bubo bubo (4); Buteo buteo (28); Carduelis spinus (1); Chloris chloris (1); Ciconia ciconia (1); Coccothraustes coccothraustes (1); Columba livia (4); Corvus corone (8); Corvus frugilegus (2); Corvus monedula (1); Cyanistes caeruleus (1); Cygnus olor (14); Dendrocopos medius (1); Erithacus rubecula (1); Falco peregrinus (4); Falco subbuteo (1); Falco tinnunculus (2); Fulica atra (1); Larus cachinnans (1); Larus michahellis (5); Larus ridibundus (1); Mergus merganser (1); Milvus milvus (14); Nycticorax nycticorax (1); Parus major (2); Passer domesticus (2); Perdix perdix (2); Phalacrocorax carbo (2); Podiceps cristatus (4); Pyrrhocorax graculus (1); Stercorarius skua (1); Strix aluco (1); Sturnus vulgaris (1); Sylvia atricapilla (1); Turdus iliacus (1); Turdus merula (24);* |
| | | Cutaneous | *Collyriclum faba* | | | | |
| | | Respiratory | *Cytodites nudus, Diplotriaena sp., Morishitium sp., Serratospiculum sp., Syngamus tracheae* | | | | |
| | | Muscular | *Sarcocystis* sp. | | | | |
| | | Haemoparasites | *Microfilaria sp.* | | | | |
| | | Systemic | *Toxoplasma gondii* | | | | |

| | | | | | | | |
|---|---|---|---|---|---|---|---|
| | | | | | | | *Turdus philomelos (1); Tyto alba (3); Vanellus vanellus (2)* |
| | Endoparasitosis | Trichomonosis | *Trichomonas gallinae* | 84 / 6.7% | 1 / 0.3% | 85 / 5.3% | *13 sp.: Carduelis carduelis (6); Carduelis spinus (10); Chloris chloris (35); Coccothraustes coccothraustes (1); Columba livia (3); Emberiza citrinella (2); Fringilla coelebs (17); Montifringilla nivalis (1); Parus major (2); Passer domesticus (3); Pyrrhula pyrrhula (1); Serinus serinus (2); Streptopelia decaocto (2)* |
| | | Capillariosis | *Capillaria sp., C. contorta* | 10 / 0.8% | 24 / 6.6% | 34 / 2.1% | *9 sp.: Accipiter gentilis (1); Accipiter nisus (3); Aquila chrysaetos (2); Buteo buteo (17); Corvus corone (6); Falco peregrinus (1); Lanius collurio (1); Milvus milvus (1); Strix aluco (2)* |
| | | Avian malaria | *Plasmodium sp., P. matutinum, P. vaughani* | 9 / 0.7% | 2 / 0.5% | 11 / 0.7% | *3 sp.: Alcedo atthis (1); Buteo buteo (1); Turdus merula (9)* |
| | | Trypanosomiasis | *Trypanosoma sp.* | 7 / 0.6% | 0 / 0.0% | 7 / 0.4% | *1 sp.: Tachymarptis melba (7)* |
| | | Coccidiosis | *Caryospora sp., Isospora sp.* | 5 / 0.4% | 1 / 0.3% | 6 / 0.4% | *3 sp.: Corvus corone (1); Falco tinnunculus (1); Passer domesticus (4)* |
| | Ectoparasitosis | Ectoparasitosis | *Anaticola sp., Simuliidae* | 1 / 0.1% | 15 / 4.1% | 16 / 1% | *10 sp.: Buteo buteo (2); Ciconia ciconia (1); Corvus corone (1); Corvus monedula (1); Cygnus olor (1); Gypaetus barbatus (2); Milvus milvus (1); Tachymarptis melba (5); Tetrao urogallus (1); Turdus merula (1)* |
| | | Myiasis | Undefined fly larvae | 0 / 0.0% | 3 / 0.8% | 3 / 0.2% | *3 sp.: Bubo bubo (1); Ciconia ciconia (1); Falco tinnunculus (1)* |
| | | Knemidokoptiasis | *Knemidokoptes sp.* | 1 / 0.1% | 0 / 0.0% | 1 / 0.1% | *1 sp.: Turdus philomelos (1)* |
| Viral | Usutu virus infection | Usutu virus | | 90 / 7.2% | 0 / 0.0% | 90 / 5.6% | *13 sp.: Anas platyrhynchos (1); Apus apus (1); Athene noctua (1); Corvus corone (3); Corvus frugilegus (5); Cyanistes caeruleus (2); Cygnus olor (1);* |

| | | | | | | | |
|---|---|---|---|---|---|---|---|
| | | | | | | | *Delichon urbicum (2); Emberiza citrinella (1); Fringilla coelebs (1); Passer domesticus (2); Turdus merula (68); Turdus philomelos (2)* |
| | | Paramyxovirosis | Avian orthoavulavirus 1 | 43 / 3.4% | 0 / 0.0% | 43 / 2.7% | *1 sp.: Columba livia (43)* |
| | | Avipox | Avipoxvirus | 10 / 0.8% | 0 / 0.0% | 10 / 0.6% | *7 sp.: Asio otus (1); Columba livia (1); Columba palumbus (1); Fringilla coelebs (1); Parus major (2); Passer domesticus (3); Phalacrocorax carbo (1)* |
| | | Avian influenza | Influenza A virus | 2 / 0.2% | 0 / 0.0% | 2 / 0.1% | *2 sp.: Ardea cinerea (1); Larus michahellis (1)* |
| | | Circovirosis | Pigeon Circovirus, Avian Circovirus | 2 / 0.2% | 0 / 0.0% | 2 / 0.1% | *2 sp.: Columba palumbus (1); Sitta europaea (1)* |
| | | Herpesvirus | Herpesvirus, Hepatosplenitis infectiosa strigum | 1 / 0.1% | 1 / 0.3% | 2 / 0.1% | *2 sp.: Bubo bubo (1); Ciconia ciconia (1)* |
| Total n= | | | | **n=396** | **n=190** | **n=586** | |
| **Intoxication** (n=114) | Pesticides | Carbamate | | 28 / 2.2% | 0 / 0.0% | 28 / 1.7% | *9 sp.: Accipiter gentilis (2); Aquila chrysaetos (2); Buteo buteo (5); Corvus corone (3); Falco peregrinus (9); Falco tinnunculus (2); Gypaetus barbatus (1); Milvus migrans (1); Milvus milvus (3)* |
| | | Chloralose | | 18 / 1.4% | 0 / 0.0% | 18 / 1.1% | *4 sp.: Buteo buteo (5); Columba livia (4); Corvus corone (6); Milvus milvus (3)* |
| | | Anticoagulant Rodenticide | | 4 / 0.3% | 0 / 0.0% | 4 / 0.2% | *2 sp.: Columba livia (2); Passer domesticus (2)* |
| | | Organophosphate | Dimethoat, Diazinon and others | 8 / 0.7% | 0 / 0.0% | 8 / 0.5% | *3 sp.: Corvus monedula (1), Milvus milvus (3), Pyrrhocorax graculus (4)* |
| | | Anti-cholinesterase | | 4 / 0.3% | 0 / 0.0% | 4 / 0.2% | *1 sp.: Buteo buteo (4)* |
| | Pharmaceuticals | Pentobarbital | | 21 / 1.7% | 3 / 0.8% | 24 / 1.5% | *5 sp.: Aquila chrysaetos (4); Buteo buteo (5); Columba livia (6); Gyps fulvus (1); Milvus milvus (8)* |
| | | NSAID | | 2 / 0.2% | 0 / 0.0% | 2 / 0.1% | *2 sp.: Accipiter nisus (1); Buteo buteo (1)* |
| | Heavy metals | Copper | | 9 / 0.7% | 3 / 0.8% | 12 / 0.7% | *1 sp.: Cygnus olor (12)* |

| | | | | | | |
|---|---|---|---|---|---|---|
| | Lead | | 4 / 0.3% | 0 / 0.0% | 4 / 0.2% | *2 sp.: Aquila chrysaetos (2); Cygnus cygnus (2)* |
| | Multiple toxins | | 4 / 0.3% | 0 / 0.0% | 4 / 0.2% | *4 sp.: Aquila chrysaetos (1); Buteo buteo (1); Milvus migrans (1); Milvus milvus (1)* |
| | No toxic substance verified | | 6 / 0.5% | 0 / 0.0% | 6 / 0.4% | *3 sp.: Corvus corone (4); Milvus milvus (1); Pica pica (1)* |
| Total n= | | | **n=108** | **n=6** | **n=114** | |
| **Trauma** (n=370) | Non-specific Trauma | Sharp, blunt (non-specific) | 243 / 19.4% | 36 / 9.9% | 279 / 17.3% | *52 sp.: Accipiter gentilis (2); Accipiter nisus (7); Alcedo atthis (1); Anas platyrhynchos (7); Anser anser (1); Anser indicus (1); Apus apus (1); Aquila chrysaetos (14); Ardea cinerea (1); Asio otus (1); Bubo bubo (9); Buteo buteo (22); Carduelis carduelis (5); Carduelis spinus (1); Chloris chloris (4); Ciconia ciconia (13); Coccothraustes coccothraustes (1); Columba livia (8); Corvus cornix (1); Corvus corone (20); Corvus frugilegus (7); Corvus monedula (1); Cyanistes caeruleus (7); Cygnus olor (9); Delichon urbicum (2); Emberiza citrinella (2); Erithacus rubecula (1); Falco peregrinus (10); Falco tinnunculus (6); Fringilla coelebs (3); Fulica atra (1); Gypaetus barbatus (2); Hirundo rustica (2); Lanius collurio (1); Larus michahellis (2); Larus ridibundus (6); Milvus migrans (2); Milvus milvus (36); Parus major (2); Passer domesticus (5); Perdix perdix (1); Phasianus colchicus (1); Pica pica (4); Picus viridis (1); Pyrrhocorax graculus (2); Scolopax rusticola (1); Strix aluco (5); Sturnus vulgaris (17);* |

| | | | | | | |
|---|---|---|---|---|---|---|
| | | | | | | *Tachymarptis melba (2); Tetrao urogallus (2); Turdus merula (13); Tyto alba (3)* |
| | Predation | Sharp trauma caused by predators | 37 / 3% | 1 / 0.3% | 38 / 2.4% | *14 sp.: Anas platyrhynchos (1); Apus apus (2); Buteo buteo (4); Ciconia ciconia (3); Columba livia (5); Corvus corone (5); Cygnus olor (7); Falco tinnunculus (1); Jynx torquilla (1); Larus michahellis (1); Milvus milvus (5); Parus major (1); Turdus merula (1); Tyto alba (1)* |
| | Poaching-related trauma | Illegal killing (gunshot, other deliberate trauma) | 30 / 2.4% | 0 / 0.0% | 30 / 1.9% | *11 sp.: Anas platyrhynchos (2); Aquila chrysaetos (2); Ardea alba (1); Ardea cinerea (5); Bubo bubo (1); Columba livia (5); Corvus corone (6); Corvus frugilegus (3); Corvus monedula (2); Gypaetus barbatus (1); Pica pica (2)* |
| | Electrocution | Collision with electric line | 11 / 0.9% | 1 / 0.3% | 12 / 0.7% | *7 sp.: Accipiter gentilis (1); Aquila chrysaetos (1); Bubo bubo (1); Ciconia ciconia (4); Corvus corone (1); Falco tinnunculus (2); Milvus milvus (2)* |
| | Traumatic foreign body | Fishhook, wood<br>in skin | 5 / 0.4% | 0 / 0.0% | 5 / 0.3% | *4 sp.: Ciconia ciconia (1); Cygnus olor (2); Fulica atra (1); Pernis apivorus (1)* |
| | Interspecific aggression | Observed with Red Kite (*Milvus milvus*), Feral Pigeon (*Columba livia*) | 3 / 0.2% | 0 / 0.0% | 3 / 0.2% | *2 sp.: Columba livia (1); Milvus milvus (2)* |
| | Intraspecific aggression | Observed with Golden eagle (*Aquila chrysaetos*) | 2 / 0.2% | 0 / 0.0% | 2 / 0.1% | *1 sp.: Aquila chrysaetos (2)* |
| | Automutilation | Self-inflicted trauma | 1 / 0.1% | 0 / 0.0% | 1 / 0.1% | *1 sp.: Milvus milvus (1)* |
| Total n= | | | **n=328** | **n=42** | **n=370** | |
| **Neoplasia**<br>(n=12) | Adenocarcinoma | | 3 / 0.2% | 0 / 0.0% | 3 / 0.2% | *1 sp.: Buteo buteo (3)* |
| | Lymphoma/<br>Lymphosarkoma | | 3 / 0.2% | 0 / 0.0% | 3 / 0.2% | *3 sp.: Bubo bubo (1); Garrulus glandarius (1); Passer domesticus (1)* |
| | Fibrosarcoma | | 0 / 0.0% | 1 / 0.3% | 1 / 0.1% | *1 sp.: Tetrao urogallus (1)* |
| | Meningioma | | 1 / 0.1% | 0 / 0.0% | 1 / 0.1% | *1 sp.: Cygnus olor (1)* |

| | | | | | | |
| --- | --- | --- | --- | --- | --- | --- |
| | Myelic leucosis | | 1 / 0.1% | 0 / 0.0% | 1 / 0.1% | *1 sp.: Accipiter gentilis (1)* |
| | Rhabdomyosarkoma | | 1 / 0.1% | 0 / 0.0% | 1 / 0.1% | *1 sp.: Larus michahellis (1)* |
| | Ovarial Teratoma | | 1 / 0.1% | 0 / 0.0% | 1 / 0.1% | *1 sp.: Fulica atra (1)* |
| | Thyroid Carcinoma | | 0 / 0.0% | 1 / 0.3% | 1 / 0.1% | *1 sp.: Corvus corone (1)* |
| Total n= | | | **n=10** | **n=2** | **n=12** | |
| **Non-specific Inflammation**<br>(n=218) | Multisystemic | Inflammation present in ≥ two organs | 23 / 1.8% | 41 / 11.3% | 64 / 4% | *20 sp.: Accipiter gentilis (2); Accipiter nisus (1); Ardea cinerea (2); Bubo bubo (3); Buteo buteo (7); Ciconia ciconia (1); Columba livia (7); Columba palumbus (1); Corvus corone (15); Cyanistes caeruleus (1); Cygnus olor (2); Falco tinnunculus (1); Milvus milvus (5); Passer domesticus (2); Phalacrocorax carbo (1); Pica pica (1); Pyrrhocorax graculus (1); Strix aluco (2); Turdus merula (8); Tyto alba (1)* |
| | Hepatitis | | 10 / 0.8% | 21 / 5.8% | 31 / 1.9% | *9 sp.: Apus apus (1); Buteo buteo (8); Chloris chloris (2); Columba livia (3); Corvus corone (1); Cygnus olor (9); Falco subbuteo (1); Milvus milvus (3); Passer domesticus (3)* |
| | Pneumonia | | 12 / 1% | 14 / 3.8% | 26 / 1.6% | *18 sp.: Accipiter nisus (2); Ardea cinerea (1); Athene noctua (1); Bubo bubo (2); Carduelis carduelis (1); Chloris chloris (1); Ciconia ciconia (5); Corvus corax (1); Corvus corone (2); Corvus frugilegus (1); Cygnus olor (1); Emberiza citrinella (1); Fulica atra (1); Lyrurus tetrix (1); Milvus milvus (1); Passer domesticus (2); Pyrrhocorax graculus (1); Strix aluco (1)* |
| | Enterocolitis | | 18 / 1.4% | 3 / 0.8% | 21 / 1.3% | *7 sp.: Aquila chrysaetos (1); Chloris chloris (1); Columba livia (1); Corvus corone (11); Cygnus olor (4); Passer* |

| | | | | |
|---|---|---|---|---|
| | | | | *domesticus (2); Stercorarius skua (1)* |
| Pharyngitis, Oesophagitis, Ingluvitis | 9 / 0.7% | 2 / 0.5% | 11 / 0.7% | *8 sp.: Accipiter nisus (1); Bubo bubo (1); Buteo buteo (1); Carduelis carduelis (3); Chloris chloris (1); Columba livia (2); Cygnus olor (1); Pyrrhocorax graculus (1)* |
| Conjunctivitis | 9 / 0.7% | 1 / 0.3% | 10 / 0.6% | *4 sp.: Carduelis spinus (1); Delichon urbicum (1); Phoenicurus ochruros (7); Sylvia atricapilla (1)* |
| Gastritis | 3 / 0.2% | 4 / 1.1% | 7 / 0.4% | *6 sp.: Ardea cinerea (1); Bubo bubo (1); Buteo buteo (1); Ciconia ciconia (1); Mergus merganser (2); Tyto alba (1)* |
| Dermatitis | 4 / 0.3% | 2 / 0.5% | 6 / 0.4% | *4 sp.: Buteo buteo (2); Carduelis carduelis (1); Corvus corax (1); Milvus milvus (2)* |
| Encephalitis | 4 / 0.3% | 2 / 0.5% | 6 / 0.4% | *5 sp.: Accipiter nisus (1); Columba livia (1); Corvus corone (1); Falco peregrinus (1); Turdus merula (2)* |
| Pododermatitis | 2 / 0.2% | 4 / 1.1% | 6 / 0.4% | *5 sp.: Anas platyrhynchos (1); Buteo buteo (1); Cygnus olor (2); Fulica atra (1); Turdus merula (1)* |
| Aerosacculitis | 3 / 0.2% | 2 / 0.5% | 5 / 0.3% | *2 sp.: Buteo buteo (4); Milvus milvus (1)* |
| Myocarditis | 2 / 0.2% | 3 / 0.8% | 5 / 0.3% | *4 sp.: Aquila chrysaetos (2); Asio otus (1); Garrulus glandarius (1); Turdus merula (1)* |
| Coelomitis | 4 / 0.3% | 0 / 0.0% | 4 / 0.2% | *4 sp.: Corvus corone (1); Cyanistes caeruleus (1); Cygnus olor (1); Turdus merula (1)* |
| Arthritis | 2 / 0.2% | 1 / 0.3% | 3 / 0.2% | *3 sp.: Cygnus olor (1); Falco peregrinus (1); Strix aluco (1)* |
| Ophthalmitis | 2 / 0.2% | 1 / 0.3% | 3 / 0.2% | *2 sp.: Apus apus (2); Buteo buteo (1)* |
| Splenitis | 0 / 0.0% | 3 / 0.8% | 3 / 0.2% | *3 sp.: Ciconia ciconia (1); Corvus corone (1); Falco subbuteo (1)* |

| | | | | | | |
|---|---|---|---|---|---|---|
| | Parabronchitis | | 1 / 0.1% | 1 / 0.3% | 2 / 0.1% | *2 sp.: Corvus corax (1); Passer domesticus (1)* |
| | Stomatitis | | 0 / 0.0% | 2 / 0.5% | 2 / 0.1% | *2 sp.: Accipiter gentilis (1); Ciconia ciconia (1)* |
| | Abscess | | 1 / 0.1% | 0 / 0.0% | 1 / 0.1% | *1 sp.: Cygnus olor (1)* |
| | Adenitis | Glandula uropygialis | 1 / 0.1% | 0 / 0.0% | 1 / 0.1% | *1 sp.: Parus major (1)* |
| | Tracheitis | | 0 / 0.0% | 1 / 0.3% | 1 / 0.1% | *1 sp.: Aquila chrysaetos (1)* |
| Total n= | | | **n=110** | **n=108** | **n=218** | |
| **Miscellaneous**<br>(n=93) | Stomach obstruction | | 15 / 1.2% | 0 / 0.0% | 15 / 0.9% | *2 sp.: Aquila chrysaetos (1); Ciconia ciconia (14)* |
| | Bait | | 6 / 0.5% | 2 / 0.5% | 8 / 0.5% | *1 sp.: Columba livia (8)* |
| | Malnutrition | | 7 / 0.6% | 1 / 0.3% | 8 / 0.5% | *4 sp.: Apus apus (2); Buteo buteo (1); Cyanistes caeruleus (4); Tyto alba (1)* |
| | Gout | | 4 / 0.3% | 2 / 0.5% | 6 / 0.4% | *5 sp.: Buteo buteo (2); Ciconia ciconia (1); Picus viridis (1); Tachymarptis melba (1); Tyto alba (1)* |
| | Liver necrosis | | 5 / 0.4% | 1 / 0.3% | 6 / 0.4% | *4 sp.: Columba livia (2); Corvus corone (2); Falco tinnunculus (1); Tyto alba (1)* |
| | Ceratinisation disorder | | 5 / 0.4% | 0 / 0.0% | 5 / 0.3% | *1 sp.: Ciconia ciconia (5)* |
| | Aspiration | Pigeons used as baits for raptors (culled for coloured plumage) | 3 / 0.2% | 1 / 0.3% | 4 / 0.2% | *4 sp.: Apus apus (1); Aquila chrysaetos (1); Ciconia ciconia (1); Corvus corone (1)* |
| | Lung edema | | 2 / 0.2% | 2 / 0.5% | 4 / 0.2% | *4 sp.: Buteo buteo (1); Ciconia ciconia (1); Montifringilla nivalis (1); Parus major (1)* |
| | Myocardial degeneration | | 4 / 0.3% | 0 / 0.0% | 4 / 0.2% | *4 sp.: Accipiter nisus (1); Alcedo atthis (1); Buteo buteo (1); Cyanistes caeruleus (1)* |
| | Rickets | | 4 / 0.3% | 0 / 0.0% | 4 / 0.2% | *1 sp.: Passer domesticus (4)* |
| | Hemosiderosis | | 1 / 0.1% | 2 / 0.5% | 3 / 0.2% | *2 sp.: Aquila chrysaetos (1); Parus major (2)* |
| | Indigestion | | 3 / 0.2% | 0 / 0.0% | 3 / 0.2% | *1 sp.: Ciconia ciconia (3)* |
| | Amyloidosis | | 0 / 0.0% | 3 / 0.8% | 3 / 0.2% | *2 sp.: Anas platyrhynchos (1); Cygnus olor (2)* |
| | Cataract | | 2 / 0.2% | 0 / 0.0% | 2 / 0.1% | *2 sp.: Falco peregrinus (1); Strix aluco (1)* |

| | | | | | |
|---|---|---|---|---|---|
| | Hemochromatosis | 2 / 0.2% | 0 / 0.0% | 2 / 0.1% | *2 sp.: Columba livia (1); Corvus corone (1)* |
| | Myelopathy | 1 / 0.1% | 1 / 0.3% | 2 / 0.1% | *2 sp.: Accipiter nisus (1); Milvus milvus (1)* |
| | Myopathy | 1 / 0.1% | 1 / 0.3% | 2 / 0.1% | *2 sp.: Ciconia ciconia (1); Ciconia nigra (1)* |
| | Renal degeneration | 1 / 0.1% | 1 / 0.3% | 2 / 0.1% | *2 sp.: Falco tinnunculus (1); Gyps fulvus (1)* |
| | Stress | 2 / 0.2% | 0 / 0.0% | 2 / 0.1% | *2 sp.: Milvus milvus (1); Montifringilla nivalis (1)* |
| | Lung congestion | 0 / 0.0% | 2 / 0.5% | 2 / 0.1% | *1 sp.: Passer domesticus (2)* |
| | Cortical new bone formation | 1 / 0.1% | 0 / 0.0% | 1 / 0.1% | *1 sp.: Turdus merula (1)* |
| | Cloacal tapping | 1 / 0.1% | 0 / 0.0% | 1 / 0.1% | *1 sp.: Cygnus olor (1)* |
| | Dehydration | 1 / 0.1% | 0 / 0.0% | 1 / 0.1% | *1 sp.: Milvus milvus (1)* |
| | Kidney failure | 1 / 0.1% | 0 / 0.0% | 1 / 0.1% | *1 sp.: Milvus milvus (1)* |
| | Osteodystrophy | 1 / 0.1% | 0 / 0.0% | 1 / 0.1% | *1 sp.: Anas platyrhynchos (1)* |
| | Stomach ulceration | 0 / 0.0% | 1 / 0.3% | 1 / 0.1% | *1 sp.: Ciconia nigra (1)* |
| Total n= | | **n=73** | **n=20** | **n=93** | |
| **Unidentified cause of morbidity and mortality** (n=227) | | | | 227 / 14% | |
| **Total** | | **1252 / 77.3%** | **368 / 22.7%** | **1620 / 100%** | |

**S4 Table**: Diagnosis group, diagnosis, causative agent or aetiology, count and percentage of primary and secondary diagnoses, count and percentage of total diagnoses (primary and secondary combined), species affected with count.

### 1.5 S5 Dataset

Annex C_R code for generating heatmaps.html

### 1.6 S6 Figure

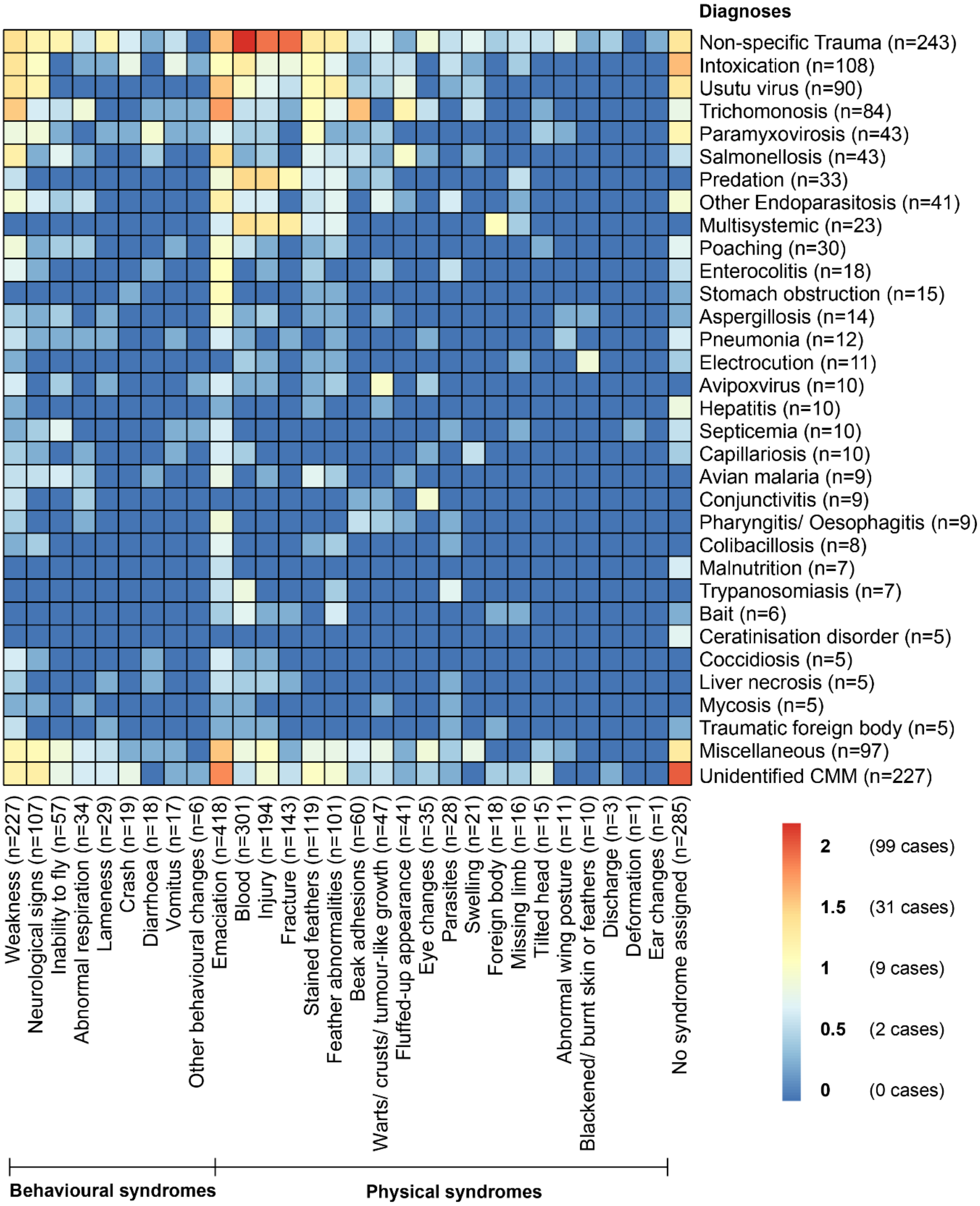

**Figure S6:** Heat map illustrating the frequencies of associations between syndromes and primary diagnosis only. Absolute case numbers of each association are presented on a logarithmic scale, using $\log_{10}(n+1)$ to accommodate zero values and improve visualisation across the range of case numbers. Higher frequencies are shown in warmer colours (red) and lower frequencies in colder colours (blue). Defined syndromes, separated into behavioural and physical syndromes are listed along the x-axis in descending order of frequency from left to right ending with “No syndrome assigned”. On the y-axis, diagnoses with more than 5 cases are listed in descending order from top to bottom (excluding “unidentified cause of morbidity and mortality” and “miscellaneous”, which are placed separately). Diagnoses with fewer than 5 cases are grouped under “miscellaneous”. Absence of syndrome-diagnosis association is indicated by dark blue. The most frequent combination, “non-specific trauma” and “blood,” is displayed in dark red. Colours represent absolute case numbers on a logarithmic scale. Therefore, the same colour intensity does not necessarily indicate the same strength of association across different rows or columns. To identify the most frequent association for a particular diagnosis or syndrome, colours should be compared within the corresponding row or column. The warmest colour in each row or column indicates the most frequent association within that group.

### 1.7 S7 Table

| | Simplified syndromes | Y/N | Explanation for syndromes | Assigned complex syndromes |
|---|---|---|---|---|
| **Behavioural syndromes** | General weakness | N | Sudden crash, Apathy, Lethargy, No flight response | Weakness, Crash, Emaciation |
| | Inability to fly | N | Injury, Fall, Impact on object, Alert but not able to fly | Inability to fly |
| | Fluffed up | N | Fluffed up plumage | Fluffed-up appearance |
| | Atypical behaviour | N | Circling, Incoordination, Tremors, Convulsions | Neurological signs, Other behaviour changes |
| | Abnormal Breathing | N | Rapid breathing, Breathing sounds, Open beak | Abnormal respiration |
| | Vomitus | N | Throwing up undigested food, Regurgitating | Vomitus |
| **Physical syndromes** | Injury | Y | Visible blood, fracture, Missing limb, Foreign body | Blood, Injury, Missing limb, Fracture, Foreign body |
| | Abnormal posture | Y | Hanging wing or leg, Tilted head, Lameness | Abnormal wing posture, Tilted head, Lameness, |
| | Discharge / Adhesions | Y | Beak: Material (food, saliva) around / in the beak | Beak adhesion, Ear changes, Discharge, Diarrhoea |
| | | | Head: Discharge from ears/ nose | |
| | | | Body: Adhesions around the cloaca (Diarrhoea) | |
| | Changes of Beak | Y | Change of size, form or colour | Deformation |
| | Changes of eye | Y | Swollen, Reddened, Discharge, Crusts | Eye changes |
| | Skin changes | Y | Swelling without injury; Redness, Inflammation | Swelling |
| | Feather Changes | Y | Blackened/ burnt/ discoloured/ Stained feathers, Deformed feathers, Missing/ broken feathers | Stained feathers, Feather abnormalities, Blackened/burnt skin or feathers |
| | Lumb’s/ warts | Y | Unusual growth, Mass | Warts/crusts/tumour-like growth |
| | Parasites | Y | Any visible Parasites | Parasites |

**S7 Table**: Simplified and refined syndrome catalogue developed based on stakeholder evaluation and feedback and subsequently integrated into the internationally available, multilingual ornitho.ch platform (web-based version only). Y = Yes; No=No depending if the syndrome is assigned to specific anatomical regions.
